# A chloroplast protein interactome reveals novel complexes and extensive cross-talk between metabolic pathways

**DOI:** 10.64898/2026.12.01.770578

**Authors:** Lianyong Wang, Sophie K. Skanchy, Emily R. Singer, Linnea D. Hartz, Michelle Warren-Williams, Saw Kyin, Henry H. Shwe, Miriam Li, Weronika Patena, Haoyu Wu, Alice Lunardon, Matthew H. Cahn, Martin C. Jonikas

## Abstract

Chloroplasts perform photosynthesis and support diverse metabolic pathways, yet how their proteins are regulated and organized into complexes remains incompletely understood. Here, we present a chloroplast protein interactome comprising 9,200 interactions among 3,371 proteins, obtained by affinity purification-mass spectrometry in the model alga *Chlamydomonas reinhardtii*. The interactome assigns poorly characterized proteins to pathways and reveals unexpected connections between pathways, including a candidate regulator of Calvin-Benson cycle enzymes, a network of photosystem II biogenesis factors, links between ATP synthesis and carbon metabolism, and cross-talk between chlorophyll, carotenoid, and heme biosynthesis. AlphaFold modeling supports selected direct interactions, and native gels resolve a putative ∼400-kDa chloroplast glycolysis metabolon. Mutant analysis shows that conserved RAIF1 is required for normal accumulation of ATP synthase subunits and that the putative phosphatase DSP6 maintains normal accumulation of the chlorophyll biosynthesis enzyme CHLH1 under high light. This resource opens new avenues for understanding and engineering chloroplast function.

**Highlights:**

- 9,200 protein-protein interactions enable discovery of chloroplast protein function.
- Interactions suggest new mechanisms regulating photosynthesis and chloroplast metabolism.
- Conserved atpI interactor RAIF1 supports chloroplast ATP synthase accumulation and photosynthetic growth.
- Putative phosphatase DSP6 maintains CHLH1 and chlorophyll accumulation in high light.

## INTRODUCTION

The chloroplast is the defining organelle of photosynthetic eukaryotes and the site of many pathways essential to the global carbon cycle and energy conversion^1,2^, including photosynthesis^3^, starch synthesis^4^, lipid metabolism^5^, amino acid synthesis^6^, isoprenoid synthesis^7^, and purine/pyrimidine synthesis^8^. The genetic manipulation of chloroplast pathways can potentially improve crop yields^9,10^, increase plant resilience^11^, and produce valuable biomolecules^12^. However, despite the chloroplast’s significance, the mechanisms governing chloroplast function and regulation remain poorly understood.

One key opportunity for advancing the understanding of chloroplast pathways is to determine the physical interactions among the proteins that carry them out. Approximately 2,000-3,000 nuclear-encoded proteins, as well as about 100 chloroplast genome-encoded proteins, function within the chloroplast as the molecular components of chloroplast pathways, according to previous proteomics^13,14^ and bioinformatics studies^15–17^. Most of these proteins are believed to localize to specific subcellular regions of the chloroplast^17^ and many are expected to form complexes to fulfill their functions in chloroplast pathways^18,19^ rather than acting alone. Indeed, core chloroplast functions are mediated by large protein complexes, including the chloroplast ribosome^20,21^, chloroplast RNA polymerase^22–24^, light-harvesting antennae^25,26^, photosystems^27,28^, cytochrome *b*_6_*f* (Cyt *b*_6_*f*) complex^29^, cyclic electron transfer complex^30^, and ATP synthase^31^. However, the interactions of most chloroplast-localized proteins are unknown, and a comprehensive chloroplast protein-protein interaction network has yet to be established. Such understanding could aid in bioengineering of chloroplast processes to address global challenges in food and fuel production.

The single-celled green alga *Chlamydomonas reinhardtii* (Chlamydomonas hereafter) is a powerful system for studying protein functions in photosynthetic eukaryotes. As a critical model organism linking ancestral photosynthetic eukaryotes and land plants^32^, studies of Chlamydomonas have revealed fundamental principles of chloroplast pathways, including photoprotection^33^, photosynthetic electron transport^30,34^, photosystem assembly^35^, thylakoid remodeling and maintenance^36,37^, pyrenoid-based carbon fixation^38,39^, chloroplast quality control^40^, chloroplast gene expression^41^, and chloroplast genome segregation^42^. Moreover, the unicellular nature and genetic tractability of Chlamydomonas have enabled it to serve as a platform for higher-throughput studies^17,43,44^ than feasible in multicellular photosynthetic organisms. Therefore, a large-scale investigation of protein-protein interactions in the Chlamydomonas chloroplast can shed new light on conserved chloroplast pathways across photosynthetic eukaryotes.

In this study, we perform affinity purification-mass spectrometry (AP-MS) analyses of 1,108 proteins to produce a protein-protein interaction network of the Chlamydomonas chloroplast. The data assign poorly characterized proteins to pathways and uncover unexpected interactions between pathways. We highlight examples of new functional hypotheses suggested by the interactome and use AlphaFold 3^45^ to predict direct binding interfaces for selected protein pairs. To illustrate how this resource can guide further investigation, we biochemically characterize selected associations and use mutant analysis to establish the functional importance of two novel interactors. Our interactome provides a new resource for generating functional hypotheses, paving the way toward the characterization of underexplored chloroplast proteins and a deeper understanding of the organization and regulation of chloroplast pathways.

## RESULTS

### Generation of a systematic interactome of 1,108 Chlamydomonas proteins

To build a high-quality chloroplast interactome, we systematically identified protein interactors of 1,108 FLAG-tagged Chlamydomonas proteins in two biological replicates by applying a previously-established affinity purification-mass spectrometry pipeline^17,46^ with modifications (STAR Methods) (Figure 1A; Table S1). Among the 1,108 FLAG-tagged bait proteins, 778 were considered poorly characterized, with 452 still unnamed (Figure 1B). To enable exploration of protein complexes specific to the Chlorophyte green algal lineage as well as complexes conserved across the eukaryotic supergroup *Archaeplastida*, the bait proteins encompassed 1,021 proteins conserved in the multicellular model green alga *Volvox carteri*, 774 proteins conserved in the polar oleaginous microalga *Coccomyxa subellipsoidea*, and 688 proteins conserved in model land plant *Arabidopsis thaliana* (hereafter Arabidopsis) (Figure S1A). The bait collection also enabled us to study not only the organization of chloroplast-localized protein complexes via 601 chloroplast-localized proteins, but also potential functional connections between the chloroplast and other cell compartments, as it contained xx proteins localized to more than one cellular compartment (Figures S1B-S1C).

**Figure 1.**
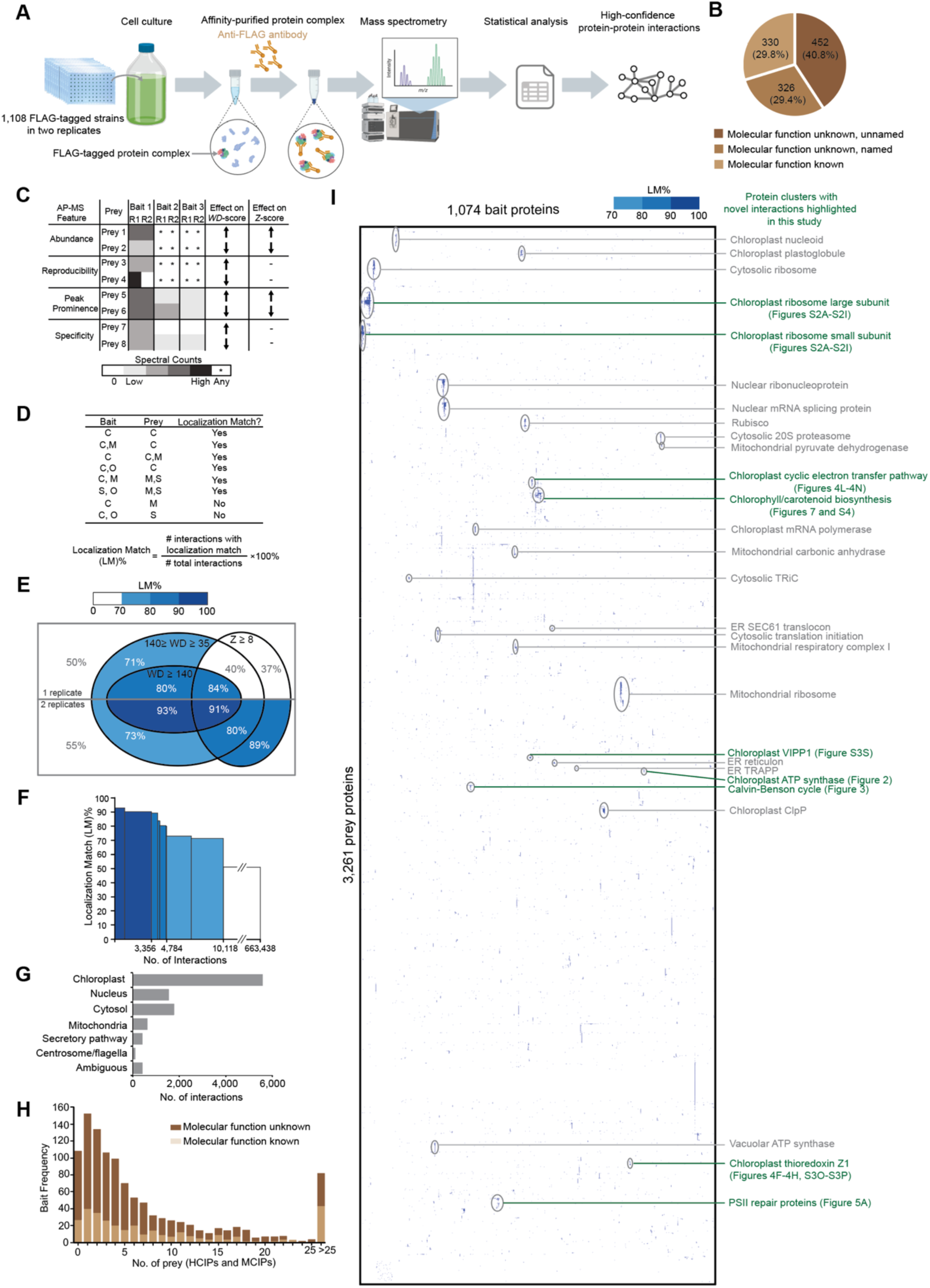
A comprehensive interaction map of chloroplast-associated proteins. (A) Affinity purification-mass spectrometry (AP-MS) pipeline. 1,108 strains, each expressing a FLAG-tagged bait protein, were cultured in two replicates. Bait proteins and any associated prey proteins were isolated using anti-FLAG affinity purification. Isolated proteins were identified by mass spectrometry analysis. Stringent statistical analyses were carried out to effectively filter out non-specific protein-protein interactions. (B) Characterization status of the bait proteins in our collection of 1,108 FLAG-tagged strains. (C) Illustration showing the impact of AP-MS features (abundance, reproducibility, peak prominence, and specificity) on WD-score and *Z*-score. (D) We defined and used a Localization Match % (LM%) metric to evaluate the quality of the data. In any set of interactions, LM% represents the percentage of these interactions where the bait and prey both localize to the same compartment. This illustration shows how localization match was determined for individual interactions and how LM% for a set of interactions is calculated. C, chloroplast; M, mitochondria; S, secretory pathway; O, others. (E) Interactions were binned based on the number of replicates where an interaction was observed (1 or 2), WD-score (< 35, ≥ 35, and ≥ 140), and *Z*-score (< 8 and ≥ 8). Localization Match (LM) % was calculated for each bin of interactions. (F) All interactions were sorted in decreasing order of LM% of their corresponding bin. The color-coding profile is consistent with that in Figure 1E. (G) The number of non-self-interactions for bait proteins per subcellular location. (H) A histogram of the number of high- and medium-confidence prey per bait, with bars color-coded to show the proportion of baits that are molecularly characterized (light brown) and molecularly uncharacterized (dark brown) based on their annotations in Phytozome V6.1. This histogram excludes self-interactions. (I) Hierarchical clustering of high-confidence and medium-confidence interactions that were not flagged for potential cross-contamination, comprising 1,074 bait and 3,261 prey proteins. Interactions are colored based on their LM%, as shown in Figure 1E. Dark, medium, and light blue indicate groups with LM ≥ 90%, 90% > LM ≥ 80%, and 80% > LM ≥ 70%, respectively. Clusters of specific interest are circled and named based on the annotations of their bait and prey proteins in the Chlamydomonas proteome V6.1. Clusters corresponding to known complexes are labeled in gray and clusters with novel protein interactions highlighted in this study are labeled in green.

### Identification of 9,200 non-self protein-protein interactions

To estimate the confidence in individual interactions obtained from our dataset, we first used established algorithms to calculate two interaction scores – Weighted D-score (WD-score)^47^ and *Z*-score^48^ (STAR Methods) – for each interaction, and then used localization match percentage (LM%) to estimate the relative confidence of each interaction according to its two interaction scores.

WD-score and *Z*-score (STAR Methods) are well-established quantitative algorithms. The WD-score quantifies each interaction based on its abundance, reproducibility, peak prominence, and specificity, whereas the *Z*-score statistically assesses the deviation of the prey protein’s abundance with a particular bait from that prey’s mean abundance across all baits (Figure 1C). These scores provide complementary measures of enrichment, as used in previous large-scale AP-MS studies^49^. In our dataset, the *Z*-score helped recover interactions involving abundant proteins that yielded low WD-scores. For example, in our study, the previously-known interaction between abundant proteins Rubisco and its linker protein EPYC1^38,50,51^ showed a low WD-score but high *Z*-score (Table S2).

To combine multiple metrics into a single measure of the quality of an interaction, we introduced LM% (Figures 1D and S1D). The LM% metric assesses how often interactors that fell within a specific range of WD-score, *Z*-score, and number of replicates co-localized in the chloroplast, mitochondria, or secretory pathway. For bait localizations, we used the experimentally-determined protein localizations observed in our previous studies^17,46^ (Table S1) and for prey localizations, we used the localizations predicted by the machine-learning localization classifier PB-Chlamy^17^ (Table S3). Theoretically, a physical protein-protein interaction can occur only when two proteins are within the same compartment, so interactions are more likely to be genuine when the interactors are observed in the same compartment. Thus, here we interpreted that a high LM% reflects a high reliability of the interaction data.

We classified interactions according to the number of replicates and WD- and *Z*-scores, which allowed us to assign an LM% to each individual interaction based on the LM% calculated for the set this interaction fell into (Figure 1E). Using this framework, we identified 4,784 <u>H</u>igh-<u>C</u>onfidence Interacting <u>P</u>airs (HCIPs) (LM% ≥ 80) and 5,334 <u>M</u>edium-<u>C</u>onfidence Interacting <u>P</u>airs (MCIPs) (80 > LM% ≥ 70) (Figure 1F). Of these, 3,869 HCIPs and 5,331 MCIPs are pairs of distinct proteins (non-self-interactions). The resulting protein-protein interaction network, comprised of 9,200 total non-self HCIPs and MCIPs, accounts for 1.39% of all observed non-self-interactions (Table S4). It consists of 5,567 interactions for chloroplast-localized bait proteins and 3,633 interactions for bait proteins not localized to the chloroplast (Figure 1G) and covers 3,371 proteins, of which 2,133 have multiple non-self-interactions (Figure S1E). This includes 1,001 bait proteins with at least one non-self-interaction (Figure 1H). Altogether, our HCIPs and MCIPs represent a high-quality set of protein-protein interactions, primarily involving chloroplast proteins.

### Recovery of many known complexes validates dataset quality

Hierarchical clustering analysis of our interaction network (Figure 1I) further validated the quality of our dataset. We observed 28 major clusters corresponding to known complexes and pathways, of which 14 are chloroplast-associated, including the chloroplast ribosome large and small subunits, Rubisco, chloroplast ATP synthase, ClpP protease complex, and others (Figure 1I). Analysis of these clusters recovered many previously-known interactions. For example, in the interactome of the Chlamydomonas chloroplast ribosome, we recovered all 24 known small ribosomal subunit proteins and all 32 known large ribosomal subunit proteins^21,52^ as either HCIPs or MCIPs (Figures S2A and S2B). In addition to these core ribosome components, we identified seven other close interactors with the chloroplast ribosome (Figures S2C-S2H) that were recently detected in an affinity purification-mass spectrometry study of the chloroplast ribosome^21^. Among the set of ribosome interactions, we also observed a novel interactor for the chloroplast large ribosomal subunit, Cre14.g611200, a predicted chloroplast-localized protein (Figure S2I; Table S3). The recovery of many known interactions increases our confidence in the novel interactions.

### Interactions reveal novel complexes and suggest functions for uncharacterized genes

Our dataset identified novel interactors for a vast number of the known chloroplast-associated complexes (Figure 1I; Table S4). We further discovered novel interactors for proteins that were not previously known to form complexes (Table 1; Table S4). To illustrate the value of the interaction network in advancing our knowledge of protein complexes in chloroplast pathways, below we highlight protein-protein interactions identified by this dataset in six categories that relate to the fundamental functions of chloroplasts in the following areas: ATP synthesis, carbon fixation, photosynthetic electron flow, photosystem II biogenesis, metabolism, and pigment biosynthesis (Table 1).

**Table 1.** Highlights of novel complexes from the protein interactome.

| **Category (Figures)** | **Baits** | **Prey** | **Implications** |
|---|---|---|---|
| Chloroplast ribosome<br>(Figures S2A-S2I) | **32 large and 24 small known chloroplast ribosome subunits**, RSF1, PPR7 | Cre02.g084000, RSF1, OBGE1, OBGC1, HFLX1, PPR7, Cre12.g510550, Cre14.g611200 | Validation of recently-identified ribosome-associated proteins and discovery of a strong ribosome association of predicted chloroplast transcription termination factor Cre14.g611200. |
| Thylakoid membrane biogenesis<br>(Figure S3S) | **VIPP1**, Cre03.g151600, Cre04.g228750, Cre16.g687200, Cre07.g355900 | Cre07.g333150, Cre12.g547250, Cre16.g687200, LCI24, CGE1, HSP70B, CPLD50, CPLD42, Cre03.g149250 | A novel five-subunit complex interacts with thylakoid membrane biogenesis protein VIPP1. |
| Phosphoribosyl pyrophosphate biosynthesis<br>(Figures S3T -S3V) | Cre17.g725500, Cre16.g665200 | **RPPK1**, CPL8 | Interactions of RPPK1 identify novel proteins in the phosphoribosyl pyrophosphate biosynthesis. |
| Starch metabolism<br>(Figures S3W and S3X) | LCI35 | **AMB1**, **AMB2**, **AGP1**, **AGP4** | A poorly characterized low CO<sub>2</sub>-inducible protein interacts with both enzymes in starch biosynthesis and degradation. |
| Calvin-Benson cycle<br>(Figures 3A-3I) | **GAPA1**, PRK1, CP12, CGL146 | PRK1, CP12, CGL146, Cre08.g384600, Cre14.g625000 | Complexes containing core Calvin-Benson cycle enzymes suggest cross-talk with downstream metabolic pathways and novel regulatory mechanisms through competitive binding, phosphorylation, and carbon flux partitioning. |
|  | **PGK1** | LEU1L, PPGD1, NAGK1, ACS2, APSR1, STT7 |  |
|  | **FBA3** | APSR1, PPP11 |  |
|  | **SBP1** | XPP1 |  |
|  | CPL22 | **RPE1** |  |
| ATP synthase<br>(Figures 2A-2J) | **ATPC1**, SHKF1, RAIF1, Cre10.g452350 | atpA, atpB, atpF, atpI, RPI2, PGL2 | Subunits of the chloroplast ATP synthase interact with enzymes in the Calvin cycle, the Pentose phosphate pathway, and the Shikimate pathway, revealing cross-talk between central carbon metabolism and ATP synthesis. Interaction of RAIF1 with atpF and atpI identified a novel regulator of ATP synthase. |
| Linear electron flow<br>(Figures 4A-4E) | **FNR1**, FIP2 | FIP1, FIP2, FIP3, FIP4, GPD2, Tic62 | Five newly identified protein interactors of FNR1 raise novel hypotheses of its regulatory mechanism. |
| Thioredoxin<br>(Figures 4F-4K, S3O, and S3P) | **TRXZ1** | FTRC3, THIC1, CGL79, Cre16.g665200, Cre09.g390208 | The interaction networks of chloroplast thioredoxins TRXZ1, TRXF1, TRXF2, and TRXM1 support their specific roles in the redox regulation of chloroplast pathways. |
|  | GPE1 | **TRXF1** |  |
|  | LHCB5, LHCA6, LHCA8, LHL4, ANR1, PSAO1, CHL27A, CHYB1, RFS2, ASD1, FTSH2, FDX2, CGL97, FIP2, Cre03.g183400, Cre03.g157800, Cre01.g013350, Cre05.g241000, Cre01.g009900, Cre02.g143450 | **TRXF2** |  |
|  | **TRXM1** | CGE2, AGP4 |  |
| Cyclic electron flow<br>(Figures 4L-4N) | **PETM1**, NDA3, ANR1, PGR5 | NDA3, petB, petD, petA, PETC1, ANR1, PGRL1, NDA2, Cre04.g223450 | A protein complex containing Cytochrome *b*<sub>6</sub>*f*, PGR5, PGRL1, ANR1, NDA3, and NDA2 provides novel insights into the regulation of cyclic electron flow. |
| Photosystem II biogenesis and repair<br>(Figures 5A-5D) | **HCF136**, **HCF244**, OHP2, FKB16B, FKB19, CGLD14, CGL30, Cre03.g198850, Cre13.g564050, Cre03.g169900, MSC1, PSBP1, PSBP3, PSBP4, DEG8 | D1, CYN38, FKB16B, FKB18, FKB19, CGL30, CPLD31, Cre03.g198850, Cre13.g564050, MSRB3, Cre07.g334900, Cre16.g684750, Cre16.g694500, CPLD61, Cre16.g655150, Cre08.g361850, PSBP1, PSBP3, PSBP4, DEG8, DEG5 | A dense network of interactions identifies multi-subunit complex(es) with likely roles in Photosystem II biogenesis and repair, including multiple peptidyl-prolyl cis-trans isomerases, multiple PSBP-like domain-containing proteins, one PSBQ-like domain containing protein, one TPM domain protein, one oxidized methionine repair protein, one DnaJ-like protein, and multiple poorly-characterized interactors. |
| Chloroplast glycolysis<br>(Figure 6B and 6C) | **GPE1** | PGI1, PFK1, FBP1, FBP2, RPPK2, THI4 | Interactions of GPE1 with downstream enzymes identify GPE1 as a regulatory hub in chloroplast glycolysis, PRPP biosynthesis, and the thiazole branch of thiamine biosynthesis. |
| Riboflavin metabolism<br>(Figures 6D-6F) | **RFK2**, RFD1 | RFD1, Cre05.g234638 | A protein complex suggests a coordination between riboflavin biosynthesis and riboflavin consumption. |
| Chlorophyll biosynthesis<br>(Figures 7 and S4) | **FLU1** | FEC1 | Complexes of core chlorophyll biosynthesis enzymes suggest novel regulatory mechanisms and cross-talk with heme and carotenoid biosynthesis. |
|  | **PBGD1** | PWD1 |  |
|  | ICB1, ICB2 | **UROD3** |  |
|  | **CHLI1** | ICB4, CHLI2 |  |
|  | DSP6 | **CHLH1**, GUN4 |  |
|  | ICB3 | **CHLH2** |  |
|  | LCAA1, CGL5 | **CHL27B**, CGLD9 |  |
|  | ICB5 | **chlL**, chlN |  |
|  | **DVR1**, ICB7 | ELIP6, ICB6, ICB7, CHLG1 |  |
|  | **CHLP1,** LIL3, DVR1, PDS1, ZDS1, ZEP1, CGL129, TEF13, CLD1 | LIL3, FEC1, FLU1, DVR1, CGLD10, Cre12.g534250, Cre12.g549350, ZEP1, CGL129, CPLD62, CGL56, TEF13, PPX1, LCAA1, CLD1, TEF11, TEF30, ICLI1, ICLI2, ICLI3 |  |
|  | **CAO1** | ICB8 |  |

### ATP synthesis: chloroplast ATP synthase subunits interact with central carbon metabolism enzymes and poorly characterized proteins

The chloroplast ATP synthase is a multi-subunit protein complex responsible for synthesizing ATP from ADP and inorganic phosphate (Pi), powered by the electrochemical proton (H^+^) gradient across the thylakoid membrane^31^ (Figure 2A). We observed novel interactions between subunits of ATP synthase and three poorly characterized proteins annotated as enzymes in central carbon metabolism pathways (Figure 2B). These include ATP synthase gamma subunit ATPC1 (Cre06.g259900) interactions with ribose-5-phosphate isomerase-related protein RPI2 (Cre07.g314600) in the Calvin-Benson cycle and with 6-phosphogluconolactonase-related protein PGL2 (Cre08.g370650) in the pentose phosphate pathway (Figures 2B-2C; Table S5), as well as an interaction between ATP synthase alpha subunit atpA (CreCp.g802314) and the predicted shikimate kinase SHKF1 (Cre10.g436350) in the shikimate pathway (Figure 2B).

**Figure 2.**
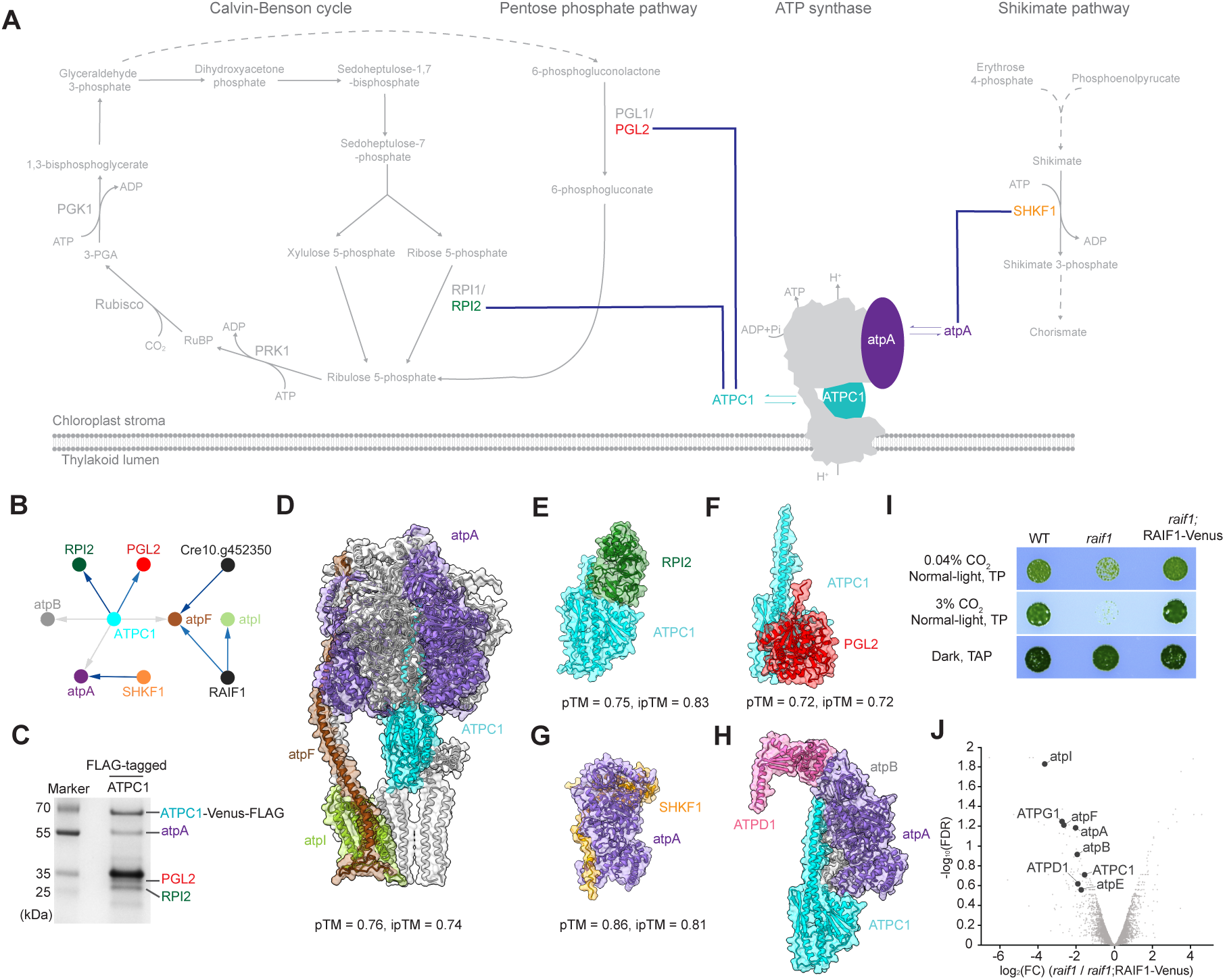
Chloroplast ATP synthase subunits physically interact with central carbon metabolism enzymes and a novel factor required for ATP synthase accumulation. (A) A diagram of the Calvin-Benson cycle, pentose phosphate pathway, ATP synthase, and shikimate pathway. The names of enzymes with newly-identified interactions are indicated in color. The color-coding of these proteins is consistently applied throughout Figure 2. Thick dark-blue lines highlight newly-identified interactions between known proteins. (B) Interaction network of the chloroplast ATP synthase highlighting novel interactions: RPI2 (Cre07.g314600) and PGL2 (Cre08.g370650) with ATPC1 (Cre06.g259900), SHKF1 (Cre10.g436350) with atpA (CreCp.g802314), Cre10.g452350 with atpF (CreCp.g802318), and RAIF1 (Cre03.g167400) with atpI and atpF. Throughout the figures, arrows depicting previously detected interactions are colored in light grey; arrows depicting novel interactions are colored in shades of blue according to their binned localization match (LM) % as shown in Figure 1E. Known components are shown in grey, and components of special interest are shown in color or black. (C) Coomassie blue-stained SDS-PAGE gel of the affinity-purified ATPC1 protein complex verifies its interactions with RPI2, PGL2, and atpA. Each labeled protein band was excised and analyzed by mass spectrometry to identify the proteins. (D) AlphaFold 3-predicted structure of the ATP synthase, highlighting ATPC1, atpA, atpF, and atpI. Structures were rotated to match the orientations of ATPC1 and atpA across Figure 2E-2H. (E) Predicted structural binding model of RPI2 to ATPC1. (F) Predicted structural binding model of PGL2 to ATPC1. (G) Predicted structural binding model of SHKF1 to atpA. (H) Predicted structural binding model of atpA, atpB (CreCp.g802323), ATPC1, and ATPD1 (Cre11.g467569) in ATP synthase. (I) Spot growth assays of wild-type, *raif1* mutant, and a complemented strain (*raif1*; RAIF1-Venus) under photoautotrophic conditions in 120 μmol photons m^−2^ s^−1^ light with either ambient air (0.04% CO₂) or elevated CO₂ (3%), and under heterotrophic conditions in darkness with acetate as the carbon source. (J) Volcano plot of whole-cell proteomics for *raif1* compared to the complemented strain (Table S7). ATP synthase subunits detected in the proteomics are shown in large points and labeled. FDR represents the BH-adjusted p-values, calculated as described in the STAR Methods. FC is the fold-change in abundance in *raif1* compared to the abundance in the complemented strain. Of the ATP synthase subunits, atpI had the most significant reduction in *raif1* (FDR < 0.05) and was 1 of only 6 proteins with reduced levels in *raif1* with FDR < 0.05, while ATPG1 and atpF were a bit above this cutoff (FDR ∼ 0.057 and FDR ∼ 0.061 respectively). atpI had >10-fold lower abundance in *raif1*; ATPG1 and atpF had >6-fold lower abundance. All ATP synthase subunits except atpH were detected and had statistically significant reductions in abundance compared to the complemented line (*t*-test p < 0.004). All protein complex models were generated using AlphaFold 3. The pTM represents the predicted template modeling score, while the ipTM indicates the accuracy of the predicted interface in a protein-protein complex.

Further supporting these interactions, AlphaFold 3 was able to predict interaction models for ATPC1-RPI2 and their Arabidopsis homologs (Figures 2E and S3A; Table S6), ATPC1-PGL2 (Figure 2F), and atpA-SHKF1 (Figure 2G). The interaction interface on ATPC1 for PGL2 appeared to be available not only on the unassembled ATPC1 monomer (Figure 2F) but also on the fully-assembled ATP synthase holoenzyme (Figure S3B), raising the possibility that binding of PGL2 could regulate ATP synthase activity by inhibiting the mechanical rotation of ATPC1 within the ATP synthase. By contrast, the potential interaction interfaces on ATPC1 for RPI2 and on atpA for SHKF1 were blocked by other subunits in the fully-assembled ATP synthase complex (Figures 2D, 2E, 2G, and 2H), suggesting that RPI2 and SHKF1 cannot bind to the fully-assembled ATP synthase and may instead regulate its biogenesis by binding to un-assembled subunits. The ATPC1 subunit is known to upregulate the translation of atpB, which in turn stimulates the translation of atpA via Control by Epistasy of Synthesis^53^. Thus, interactions with ATPC1 could regulate not only ATP synthase assembly and function, but also the synthesis of its subunits.

Intriguingly, we did not observe any high- or medium-confidence ATP synthase subunit interactions with the more abundant chloroplastic paralogs of RPI2 and PGL2, RPI1 (Cre03.g187450) and PGL1 (Cre01.g034400), respectively (Table S2)^54^. The paralogs may have distinct functions, with RPI1 and PGL1 catalyzing metabolic reactions and RPI2 and PGL2 facilitating cross-talk with ATP synthase, perhaps by acting as metabolite sensors. This idea is supported by the observation that RPI2 and, to a lesser degree, PGL2 have substitutions at key catalytic residues that could alter or eliminate catalytic activity, unlike their more abundant counterparts (Figures S3C and S3D)^55,56^.

We speculate that these interactions may regulate ATP synthase biogenesis in response to the metabolic need for ATP. RPI2 and PGL2 correspond to reactions that are one and two steps upstream, respectively, of an ATP-demanding reaction in the Calvin-Benson cycle, where they may sense the buildup of metabolites due to insufficient ATP (Figure 2A). Similarly, the reaction catalyzed by SHKF1 consumes ATP, potentially allowing the protein to directly sense ATP availability or shikimate buildup. Taken together, our results suggest potential mechanisms for cross-talk between ATP synthesis and the Calvin-Benson cycle, chloroplast pentose phosphate pathway, and shikimate pathway.

Notably, in identifying interactions with ATP synthase, our dataset shed light on the functions of several previously poorly characterized proteins. One such ATP synthase interactor is the conserved protein Cre03.g167400, which we named <u>R</u>egulator of <u>A</u>TP synthase subunits atpI and atp<u>F</u> <u>1</u> (RAIF1) as in our dataset it co-immunoprecipitated both the membrane-embedded proton-conducting component atpI and the peripheral stalk subunit atpF (Figure 2B). RAIF1 contains a conserved unknown domain *DUF3082* and three predicted transmembrane domains^57^ (Figure S3E), suggesting that it could be embedded in the thylakoid membrane and positioned to interact with the membrane-embedded F_0_ domain of the ATP synthase holoenzyme.

To further validate our findings, we examined the growth of a *raif1* knockout mutant. Supporting a functional role for RAIF1 in ATP synthase regulation, the mutant exhibited a photoautotrophic growth defect even under elevated CO₂ conditions that was completely rescued by expression of wild-type RAIF1-Venus (Figures 2I, S3E, and S3F). The growth defect was accompanied by reduced levels of several ATP synthase subunits, with F_0_ domain subunits atpI, ATPG1, and atpF showing the most pronounced reductions (Figures 2J and S3G; Table S7). These results indicate that RAIF1 is required for normal ATP synthase subunit accumulation and photosynthetic growth, potentially through its interactions with atpI and atpF. Together, these findings reveal candidate links between ATP synthase and carbon metabolism and demonstrate how the interactome can guide the discovery of factors required for ATP synthase subunit accumulation.

### Carbon fixation: novel complexes of core Calvin-Benson cycle enzymes

The Calvin-Benson cycle is one of the most critical pathways in the chloroplast, mediating the assimilation of carbon dioxide (CO_2_) into carbohydrates to support nearly all life on Earth (Figure 3A). At the heart of the Calvin-Benson cycle is the enzyme Rubisco, which adds CO_2_ to ribulose-1,5-bisphosphate (RuBP) to form 3-phosphoglycerate (3-PGA). Ten other enzymes together regenerate RuBP from 3-PGA to drive the cycle. Despite extensive study, significant gaps remain in the understanding of the post-translational regulation of the Calvin-Benson cycle and its integration with overall cellular metabolism. Our interactome revealed several novel interactors of Calvin-Benson cycle enzymes, providing molecular entry points for investigating how carbon fixation is coordinated with other chloroplast processes (Figures 3B-3F). Notably, phosphoglycerate kinase PGK1 (Cre11.g467770), which acts immediately downstream of Rubisco, interacted with the amino acid biosynthesis enzymes PPGD1 (Cre07.g344550), LEU1L (Cre01.g004500), and NAGK1 (Cre01.g015000); the acetyl-CoA synthetase ACS2 (Cre01.g055408); and the sulfate assimilation enzyme APSR1 (Cre12.g517150), as well as with the state transition kinase STT7 (Cre02.g120250; Figure 3B).

**Figure 3.**
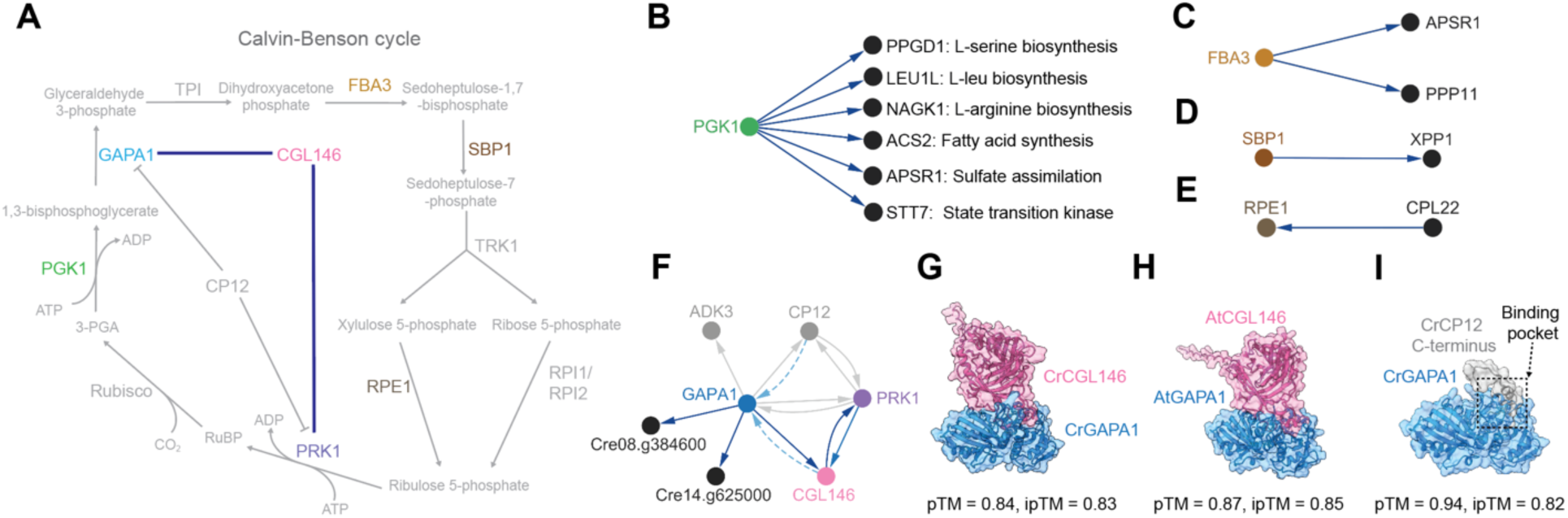
Novel complexes of core Calvin-Benson cycle enzymes. (A) A diagram of the Calvin-Benson cycle. The names of enzymes with newly-identified interactions are indicated in color. The color-coding of these proteins is consistently applied throughout Figure 3. Thick dark-blue lines highlight newly-identified interactions between known proteins. (B) Novel interactors of PGK1 (Cre11.g467770): PPGD1 (Cre07.g344550), LEU1L (Cre01.g004500), NAGK1 (Cre01.g015000), ACS2 (Cre01.g055408), APSR1 (Cre12.g517150), and STT7 (Cre02.g120250). (C) Novel interactors of FBA3 (Cre05.g234550): APSR1 (Cre12.g517150) and PPP11 (Cre03.g158050). (D) Novel interactor of SBP1 (Cre03.g185550): XPP1 (Cre03.g171600). (E) Novel interactor of RPE1 (Cre12.g511900): CPL22 (Cre16.g678000). (F) Novel interactors of GAPA1 (Cre01.g010900): Cre14.g625000, Cre08.g384600, and CGL146 (Cre12.g554600), which also interacts with PRK1 (Cre12.g554800). The dashed arrows indicate two low-confidence interactions of GAPA1. Known interactors of GAPA1: CP12 (Cre08.g380250), PRK1, and ADK3 (Cre12.g494850). (G) Predicted structural binding model of Chlamydomonas proteins CrCGL146 and CrGAPA1 generated using AlphaFold 3. (H) Predicted structural binding model of Arabidopsis proteins AtCGL146 and AtGAPA1 generated using AlphaFold 3. (I) Predicted structural binding model of the C-terminus of CrCP12 (Cre08.g380250) to CrGAPA1. The binding pocket of CrGAPA1 to CrCP12 is marked in a dashed square.

One of the most intriguing discoveries from our interactome relates to interactions involving the Calvin-Benson cycle enzymes glyceraldehyde-3-phosphate dehydrogenase GAPA1 (Cre01.g010900), which acts two steps downstream of Rubisco, and the phosphoribulokinase PRK1 (Cre12.g554800), which acts immediately upstream of Rubisco. Under dark conditions, GAPA1 and PRK1 are known to form a ternary complex bridged by the oxidized form of the protein CP12 (Cre08.g380250)^58,59^. Binding to CP12 inhibits both enzymes^60,61^, and CP12 can also protect GAPA1 from thermal inactivation^62^ and oxidative stress^63^. Our interaction dataset recovered interactions among PRK1, GAPA1, and CP12. We also identified interactions between the poorly characterized protein CGL146 (Cre12.g554600) and both PRK1 and GAPA1, suggesting that CGL146 may participate in an alternative complex with these enzymes (Figure 3F).

Further analysis by AlphaFold 3 predicted a high-confidence interface between CGL146 and GAPA1 (Figure 3G; Table S6), suggesting a direct interaction. AlphaFold 3 also predicted a high-confidence interface between Arabidopsis homologs of these proteins, AtCGL146 (AT4G38225) and AtGAPA1 (AT3G26650) (Figures 3H and S3H-S3K; Table S6), suggesting that this interaction is conserved between algae and land plants. AlphaFold 3 did not predict a high-confidence interface between CGL146 and PRK1, suggesting their interaction may be indirect. Interestingly, we did not detect an interaction between CP12 and CGL146 in our dataset (Figure 3F; Table S2). The predicted CGL146-binding surface on GAPA1 overlaps with the CP12-binding surface in the modeled GAPA1-CP12 complex (Figures 3G, 3I, and S3L; Table S6). Together, these observations raise the possibility that CGL146 and CP12 compete for GAPA1 binding and promote alternative assemblies involving GAPA1 and PRK1. By competing with CP12 for binding, CGL146 could potentially oppose the CP12-mediated inhibition of GAPA1 and PRK1 activity. Such a “partner switch” mechanism of regulation has been shown in other biological contexts to allow for rapid control of enzymatic activity in response to environmental changes, without the need for enzyme synthesis or degradation^64,65^. Together, these results identify CGL146 as a candidate conserved regulator of the GAPDH-PRK module and suggest that the activity of core Calvin-Benson cycle enzymes may be tuned by competition between alternative binding partners, providing a new molecular handle for understanding, and ultimately engineering, the regulation of carbon fixation.

### Photosynthetic electron flow: novel interactors in chloroplast electron flow regulation

Electron flow is central to photosynthesis but significant gaps remain in our knowledge of which proteins deliver electrons to their destinations within the chloroplast and how these transfers are regulated. In our dataset, we uncovered novel interactors that may regulate photosynthetic electron flow and its connections to chloroplast metabolism, as described below (Figure 4A).

**Figure 4.**
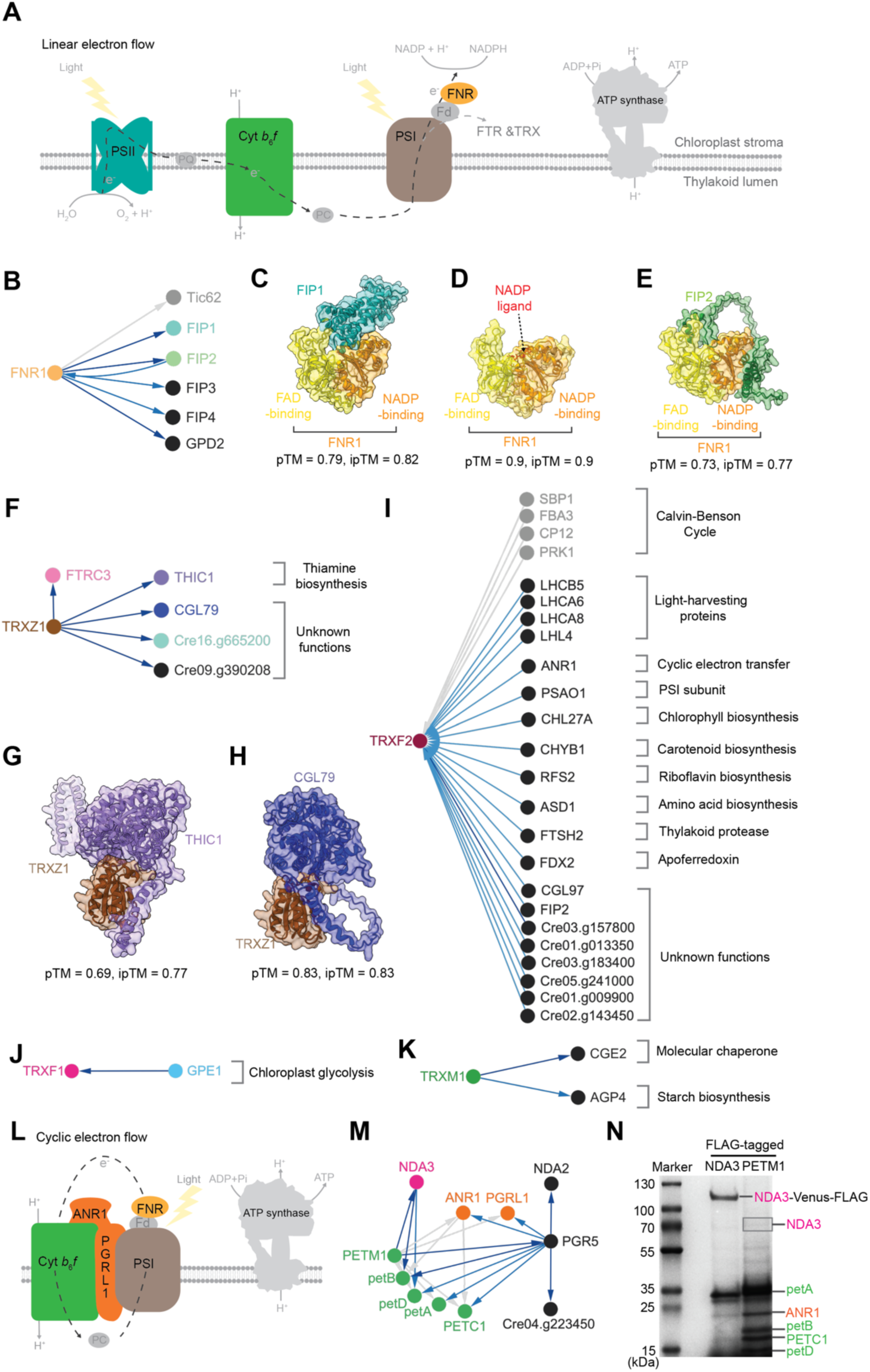
Novel interactors in chloroplast electron flow. (A) A diagram of the thylakoid membrane highlighting key components of the photosynthetic linear electron flow (LEF) pathway. The color-coding profile of the components is consistently applied in Figures 4B-4E. (B) Interaction network of FNR1 (Cre11.g476750) reveals novel interactors: FIP1 (Cre03.g189600), FIP2 (Cre09.g410250), FIP3 (Cre02.g081250), FIP4 (Cre07.g325736), and GPD2 (Cre01.g053000), in addition to the known interactor Tic62 (Cre06.g269050). (C) Predicted structural binding model of FIP1 to FNR1. FNR1 has two distinct domains, an FAD-binding domain at the N-terminus involved in binding the FAD cofactor and an NADP-binding domain at the C-terminus involved in electron transfer to NADP^+^. (D) Predicted structural binding model of NADP ligand to FNR1. The dashed arrow indicates the binding site of the NADP ligand on the NADP-binding domain of FNR1. (E) Predicted structural binding model of FIP2 to FNR1. (F) Novel HCIPs of TRXZ1 (Cre02.g142800): FTRC3 (Cre03.g193950), THIC1 (Cre05.g240850), CGL79 (Cre07.g331800), Cre16.g665200, and Cre09.g390208. (G) Predicted structural binding model of THIC1 to TRXZ1. (H) Predicted structural binding model of CGL79 to TRXZ1. (I) Interaction network for TRXF2 (Cre05.g243050). (J) Novel interactor of TRXF1 (Cre01.g066552): GPE1 (Cre16.g677450). (K) Novel interactor of TRXM1 (Cre06.g269752): CGE2 (Cre14.g632000) and AGP4 (Cre03.g188250). (L) A diagram of key components of the Chlamydomonas photosynthetic cyclic electron transfer (CEF) pathway. The color-coding profile of the components is consistently applied in Figures 4M and 4N. (M) Interaction network of cytochrome *b*_6_*f* components petA (CreCp.g802263), petB (CreCp.g802270), PETC1 (Cre11.g467689), petD (CreCp.g802264), and PETM1 (Cre12.g546150) and key CEF components PGRL1 (Cre07.g340200), PGR5 (Cre05.g242400), and ANR1 (Cre03.g164000) reveals novel HCIPs: NDA3 (Cre05.g232200), NDA2 (Cre19.g750547) and Cre04.g223450. (N) Coomassie blue-stained SDS-PAGE of the affinity-purified protein complexes of NDA3 and PETM1 verifies the interaction between NDA3 and the cytochrome *b*_6_*f* complex. Each band at the appropriate molecular weight was excised and analyzed by mass spectrometry to identify the associated proteins. Bands are labeled with the corresponding protein based on molecular weight and verification by mass spectrometry.

#### Novel interactors of Ferredoxin:NADP(H) oxidoreductase

At the core of oxygenic photosynthesis, electrons are generated by water splitting in PSII and transferred through the electron transport chain on the thylakoid membrane to contribute to the proton gradient that drives ATP synthesis (Figure 4A). The electrons are then re-energized by PSI and used to reduce the iron-sulfur protein ferredoxin, from which they are shuttled into metabolic pathways such as carbon fixation or to reduce specific proteins to regulate processes in the chloroplast. Electrons destined for metabolism are transferred from reduced ferredoxin to the major soluble electron carrier NADPH by the chloroplast ferredoxin:NADP(H) oxidoreductase (FNR) (Figure 4A). Because FNR sits at this branch point, its abundance and its partitioning between the stroma and the thylakoid membrane influence the chloroplast’s redox poise, the balance between linear and cyclic electron flow, and the production of reactive oxygen species^66,67^.

In Arabidopsis, Tic62 binds FNR and contributes to its association with thylakoid membranes^68,69^. Our dataset identified an interaction between FNR1 (Cre11.g476750) and the putative Tic62 homolog Cre06.g269050, as well as HCIPs with a predicted glycerol-3-phosphate dehydrogenase GPD2 (Cre01.g053000) and four poorly characterized proteins, which we named <u>F</u>NR Interacting <u>P</u>roteins (FIPs): FIP1 (Cre03.g189600), FIP2 (Cre09.g410250), FIP3 (Cre02.g081250), and FIP4 (Cre07.g325736) (Figure 4B). AlphaFold 3 models predicted direct interfaces between FNR1 and FIP1 or FIP2 (Figures 4C and 4E; Table S6). Intriguingly, FIP1 was predicted by AlphaFold 3 to bind the NADP-binding domain of FNR1 (Figures 4C and 4D), but a high-confidence complex was predicted only when NADP was omitted from FNR1, suggesting that FIP1 may bind NADP-free FNR1, potentially precluding NADP binding as a mechanism for regulating FNR1 activity. In contrast, we found that FIP2 was predicted by AlphaFold 3 to bind not only to the FAD-binding domain on FNR1 but also to its NADP-binding domain (Figure 4E), with an interface that shares 23 amino acids with the modeled Tic62 binding site on FNR1 (Figures S3M and S3N). Given that FIP2 is predicted to be a soluble protein, the binding of FIP2 to FNR1 could release FNR1 from the membrane or prevent the Tic62-mediated attachment of FNR1 to the membrane. Understanding how these candidate regulators affect FNR1 activity and localization could reveal how chloroplasts balance NADPH production, cyclic electron flow, and photoprotection as light availability changes.

#### Specific roles of chloroplast thioredoxins in the redox regulation of chloroplast pathways

Thioredoxins play a central role in chloroplast regulation by controlling the thiol-disulfide status of cysteine residues in target proteins in response to the chloroplast’s redox poise^70–73^. Five subtypes of chloroplast-localized thioredoxin have been identified (TRXFs, TRXMs, TRXXs, TRXYs, and TRXZ), with each believed to regulate specific pathways^74,75^. Recent proteomic studies suggest that hundreds of chloroplast proteins are redox-regulated^76,77^, but for most of these targets, the regulatory thioredoxin remains unknown. Our study lays the groundwork toward addressing this gap by identifying interactors for four chloroplast thioredoxins: TRXZ1 (Cre02.g142800), TRXF2 (Cre05.g243050), TRXF1 (Cre01.g066552), and TRXM1 (Cre06.g269752). These represent possible direct substrates and regulatory factors (Figures 4F-4K). Several of these interactions are further supported by AlphaFold structures (Figures 4G, 4H, S3O, and S3P; Table S6). TRXF2 (Cre05.g243050) was the thioredoxin with the most interactions in our dataset, interacting not only with four Calvin-Benson cycle-related proteins as previously reported^78–80^, but also with 20 other proteins, including those involved in light-harvesting; cyclic electron transfer; PSI; chlorophyll, carotenoid, riboflavin, and amino acid biosynthesis; and thylakoid protein degradation (Figure 4I), suggesting that TRXF2 could play a central role in the global redox coordination of the Calvin-Benson cycle, light harvesting, and chloroplast biosynthetic pathways.

#### PGR5 and NADH dehydrogenases associate with the cyclic electron flow machinery

Linear photosynthetic electron flow, where electrons flow from water to NADPH (Figure 4A), cannot produce sufficient ATP to meet the cell’s needs under most conditions. The cell therefore produces extra ATP by performing cyclic electron flow (CEF), where electrons flow in a cycle around PSI, pumping protons across the thylakoid membrane to produce ATP without producing reducing equivalents (Figure 4L). In Chlamydomonas, CEF is mediated by a supercomplex including PSI, Cyt *b*_6_*f*, proton gradient regulation-like1 (PGRL1, Cre07.g340200), anaerobic response 1 (ANR1, Cre03.g164000), and FNR1^30,81,82^. A key but incompletely understood player in CEF is Proton Gradient Regulation 5 (PGR5, Cre05.g242400). The Chlamydomonas *pgr5* mutant is impaired in CEF and in acidification of the thylakoid lumen, and is highly susceptible to PSI photodamage under high light. However, PGR5 was not detected in the purified algal CEF supercomplex, so whether PGR5 physically associates with the CEF machinery has remained debated^83–85^. A second open question is which NAD(P)H dehydrogenases feed electrons into CEF^84^; Chlamydomonas lacks the multi-subunit NDH complex of land plants and instead relies on type II NAD(P)H dehydrogenases for non-photochemical reduction of the plastoquinone pool^86^.

In Arabidopsis, PGR5 is required for efficient CEF and for photoprotection of PSI, and it forms a complex with PGRL1 that has been proposed to act as the ferredoxin–plastoquinone reductase^87–89^. In our interaction dataset, Chlamydomonas PGR5 co-precipitated the Cyt *b*_6_*f* subunits petA, petB, petD, and PETC1, as well as PGRL1 and ANR1 (Figure 4M), providing evidence that PGR5 is physically associated with the CEF machinery in Chlamydomonas, as in Arabidopsis. PGR5 also interacted with the chloroplast-localized type II NADH dehydrogenase NDA2 (Cre19.g750547), which had previously been implicated in Chlamydomonas CEF^90,91^.

Our data (Figure 4M) and subsequent validation by mass spectrometry of affinity-purified complexes (Figure 4N; Table S5) further indicated that another predicted NADH-dehydrogenase, NDA3 (Cre05.g232200), closely interacted with Cyt *b*_6_*f* subunits PETM1 (Cre12.g546150), petB (CreCp.g802270), and petD (CreCp.g802264). Although NDA3 was previously annotated as a mitochondrial NADH dehydrogenase, we previously observed that fluorescently-tagged NDA3 localized to the chloroplast^17^. Taken together, these observations place PGR5 within the Chlamydomonas CEF machinery and suggest that two type II NADH dehydrogenases feed stromal electrons into the thylakoid electron transport chain by distinct routes: NDA2 through its association with PGR5, and NDA3 through its interaction with Cyt *b*_6_*f*. More broadly, these findings clarify the composition of the algal CEF machinery and provide a molecular framework for dissecting how photosynthetic cells balance their supply of ATP and NADPH, a central determinant of photosynthetic efficiency under fluctuating environmental conditions.

### Photosystem II biogenesis: novel interactions with candidate assembly factors

The absorption of light by photosystem II produces reactive oxygen species (ROS) that damage the photosystem’s core D1 subunit^92,93^, requiring its replacement as frequently as every 20 minutes^94^. Damaged D1 triggers a repair mechanism involving the production of new D1 protein and its assembly into PSII^95,96^ (Figure 5A). However, the repair and *de novo* assembly processes and the factors involved remain to be uncovered.

**Figure 5.**
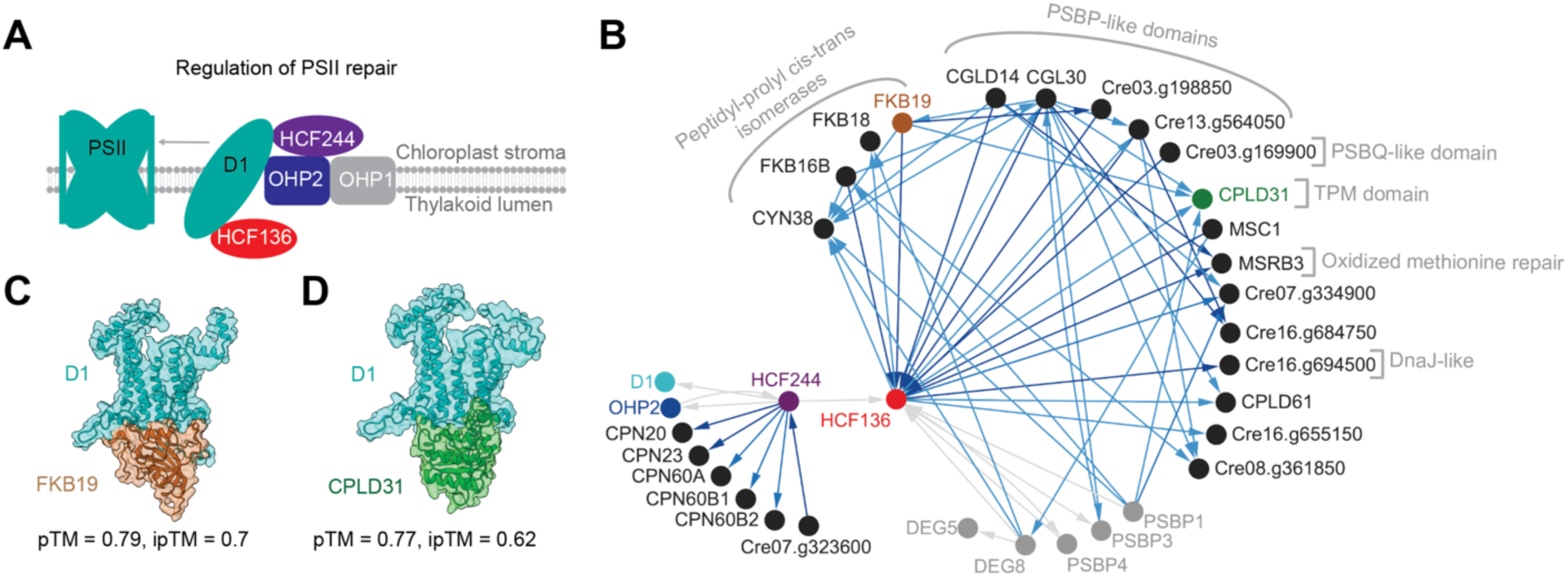
A novel complex in photosystem II biosynthesis and repair. (A) A schematic representation of key factors in the repair of the D1 subunit of PSII. The color-coding profile of the components is consistently applied in Figure 5. (B) Networks for the interactors of interest of HCF244 (Cre02.g142146) and HCF136 (Cre06.g273700) reveal novel candidates involved in PSII repair. (C) Predicted structural binding model of D1 (CreCp.g802321) to FKB19 (Cre12.g534700). (D) Predicted structural binding model of D1 to CPLD31 (Cre15.g636050).

Our data identified one or more putative complexes involved in D1 assembly into PSII, built around HCF136 (Cre06.g273700; Ycf48 in cyanobacteria), a thylakoid lumen-localized protein that plays an essential role in assembly of D1 into PSII (Figure 5B). HCF136 stabilizes D1^97–99^ and shields its catalytic residues from damage by binding to the site that is later occupied by the oxygen-evolving manganese (Mn) cluster^100^. In our interaction dataset, we observed 16 previously-undescribed interactors of interest for HCF136 (Figure 5B), in addition to recovering known interactions of HCF136 with the PSII oxygen-evolving complex-binding protein PSBP1 (Cre12.g550850) as well as PSBP-like proteins PSBP3 (Cre12.g509050) and PSBP4 (Cre08.g362900)^46^; DegP-type protease DEG8 (Cre01.g028350)^17^; and PSII biogenesis factor HCF244 (Cre02.g142146)^101^ (Figure 5B).

The novel HCF136 interactors included four predicted peptidyl-prolyl cis-trans isomerases^102^ CYN38 (Cre03.g189800), FKB16B (Cre16.g675550), FKB18 (Cre10.g466850), and FKB19 (Cre12.g534700). We hypothesize that these factors assist D1 folding by isomerizing some or all of its 14 prolines during PSII assembly. An AlphaFold 3-predicted structure suggests that FKB19 can bind directly to the photosystem II D1 subunit at the same position as HCF136 (Figures 5C and S3Q; Table S6), with the FKB19 predicted peptidyl-prolyl isomerase active site facing Proline 340 on D1 (Figure S3R). Thus, FKB19 could isomerize Proline 340 on D1.

Five of the other interactors we identified carry putative PsbP-like and PsbQ-like domains, found on proteins known to stabilize the PSII complex^103–105^. These novel interactors — CGLD14 (Cre10.g446350), CGL30 (Cre03.g198950), Cre03.g198850, Cre13.g564050, and Cre03.g169900 — could facilitate the assembly of D1 into the PSII complex. In addition, the interactor CPLD31 (Cre15.g636050) binds manganese^106^, which forms part of the crucial Mn_4_CaO_5_ oxygen-evolving catalyst, and contains a TPM domain that is also found in PSII biogenesis factors TLP18.3^107^ and Psb32^108^, further suggesting a possible role in PSII biogenesis. An AlphaFold 3-predicted structure suggests that CPLD31 can bind directly to the D1 subunit (Figure 5D; Table S6) at the same site as HCF136 (Figure S3Q), suggesting that CPLD31 could deliver Mn^2+^ to enable the assembly of the oxygen-evolving Mn_4_CaO_5_ catalyst.

Notably, most of the HCF136 interactors also interacted with other HCF136 interactors (Figure 5B), raising the possibility that these proteins may all form one large PSII biogenesis complex. Alternatively, the data are also consistent with the existence of several smaller complexes that each include HCF136, potentially representing different biogenesis intermediates. Overall, the interactors we identified provide new molecular avenues for elucidating a full picture of D1 repair and assembly.

### Metabolism: coordination across chloroplast metabolic processes

The chloroplast houses a diverse network of metabolic pathways that support photosynthesis and other cellular functions. These pathways need to be tightly controlled and coordinated. In our dataset, in addition to discovering novel interactors of known metabolic pathway components (Figures S3T-S3X; Table S4), we observed multiple interactions between known enzymes, including interactions between proteins of chloroplast glycolysis, which provides intermediates and energy to fuel biosynthetic reactions in the chloroplast, and interactions between proteins involved in riboflavin and thiamine biosynthesis, which supply critical cofactors for other pathways (Figure 6). These findings, as detailed across the specific categories below, provide evidence of coordination between pathways and molecular handles for further mechanistic exploration.

**Figure 6.**
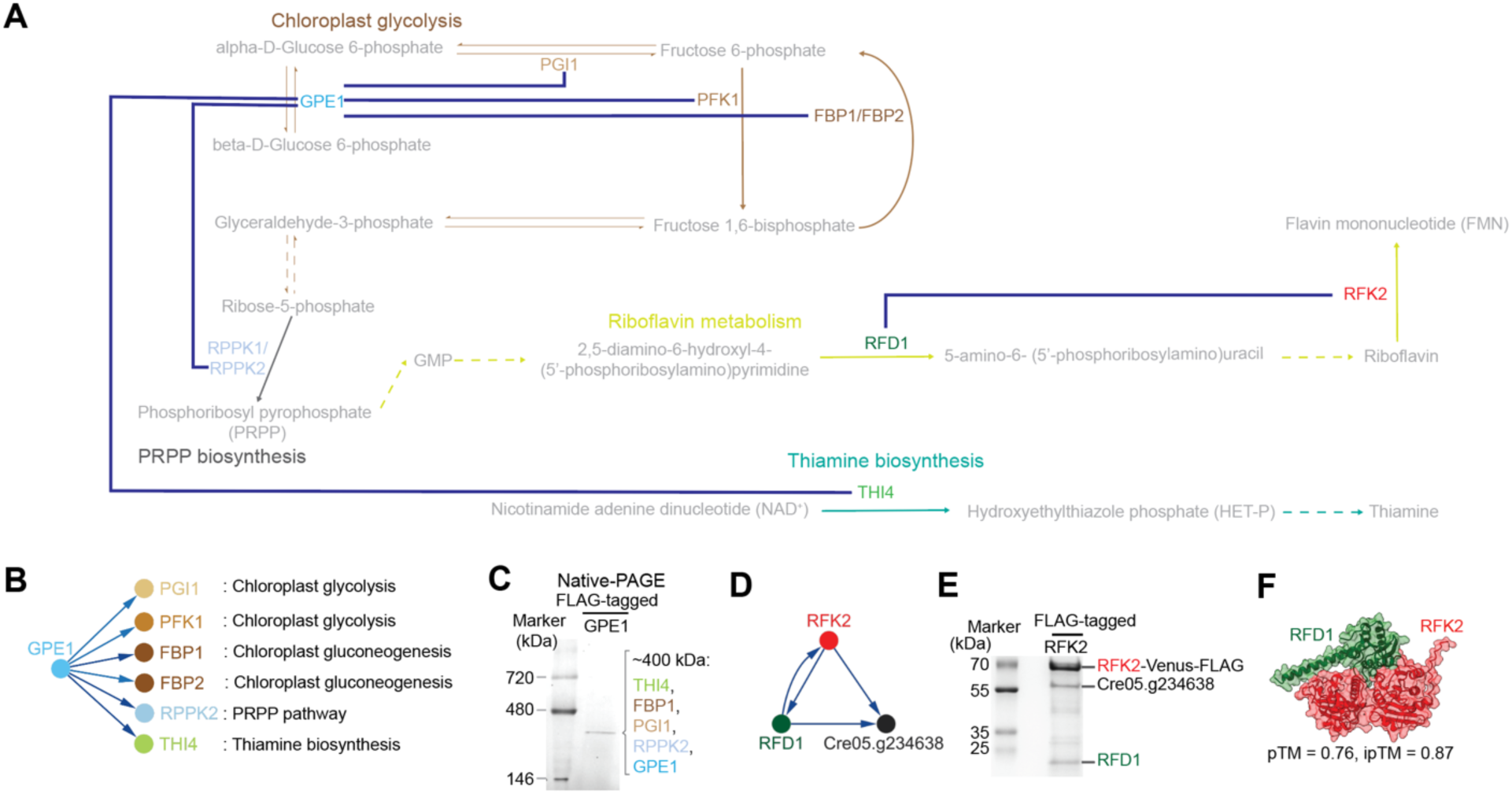
A chloroplast glycolysis metabolon and examples of cross-talk in chloroplast metabolism. (A) An overview of chloroplast glycolysis, PRPP biosynthesis, riboflavin metabolism, and thiamine biosynthesis. Enzymes with newly-identified interactions in our study are indicated in color. The color-coding profile of these enzymes is consistently applied throughout Figure 6. Thick blue lines indicate novel interactions identified between known proteins. (B) Novel interactors of GPE1 (Cre16.g677450): PGI1 (Cre03.g175400), PFK1 (Cre06.g262900), FBP1 (Cre07.g338451), FBP2 (Cre12.g510650), RPPK2 (Cre09.g394550), and THI4 (Cre04.g214150). (C) Coomassie blue-stained Native-PAGE of the affinity-purified GPE1-containing complex. The ∼400 kDa band was excised and analyzed by mass spectrometry to identify its components, including relatively high levels of THI4, FBP1, PGI1, RPPK2, and GPE1. (D) Interaction network for RFK2 (Cre01.g025250), RFD1 (Cre12.g555951), and Cre05.g234638. (E) Coomassie blue-stained SDS-PAGE of the affinity-purified RFK2 complex verifies its interaction with RFD1 and Cre05.g234638. Each band with the corresponding size was excised and analyzed by mass spectrometry to identify the corresponding protein. (F) Predicted structural binding model of RFK2 to RFD1.

#### Chloroplast glycolysis enzymes may form a metabolon

The chloroplasts of photosynthetic eukaryotes have the capacity to perform some steps of glycolysis^109,110^. In Chlamydomonas, enzymes that catalyze the upper half of the glycolysis pathway to convert glucose to glyceraldehyde 3-phosphate localize to the chloroplast^111^ (Figure 6A), whereas the enzymes that catalyze the lower half of the pathway are cytosolic. Glycolytic enzymes in the cytosol are known to form dynamic complexes (“metabolons”) that enable fine regulatory control^112^. However, whether the chloroplast-resident glycolysis enzymes assemble into analogous complexes for their function remains unknown.

In our dataset, we observed an interaction between the chloroplast glycolysis enzymes GPE1 (Cre16.g677450) and PGI1 (Cre03.g175400) (Figure 6B). GPE1, a putative glucose-6-phosphate 1-epimerase, is predicted to catalyze the anomerization of glucose 6-phosphate between alpha and beta anomers. PGI1, the downstream phosphoglucose isomerase, preferentially utilizes the alpha anomer^113,114^. The interaction between GPE1 and PGI1 raises the possibility of local substrate transfer between these enzymes, which could favor entry of glucose 6-phosphate into glycolysis. We further observed that GPE1 also interacts with the downstream upper-glycolysis enzyme PFK1 (Cre06.g262900) (Figure 6B). These interactions, taken together, suggest that these chloroplast glycolysis enzymes may form a metabolon that could enhance metabolic efficiency, analogous to glycolytic enzyme assemblies described in other systems^112,115,116^.

Intriguingly, GPE1 also interacted with gluconeogenesis enzymes FBP1 (Cre07.g338451) and FBP2 (Cre12.g510650), which promote flux in the direction opposite to PFK1 (Figure 6A); with phosphoribosyl pyrophosphate (PRPP) synthetase RPPK2 (Cre09.g394550), which may act downstream of upper glycolysis to activate ribose-5-phosphate for nucleotide synthesis^117^; and with thiamine thiazole synthase (THI4), a key enzyme in the thiazole branch of the biosynthesis of thiamine (vitamin B1)^118^ (Figures 6A and 6B). Thiamine is a precursor to essential cofactors required across many chloroplast pathways^119^. These interactions suggest possible coordination of upper glycolysis with gluconeogenesis, PRPP biosynthesis, and the thiazole branch of thiamine biosynthesis in Chlamydomonas. Supporting the existence of a single larger assembly rather than a set of independent binary interactions, we detected GPE1 and all six interactors by mass spectrometry in an approximately 400-kDa band isolated by affinity purification of FLAG-tagged GPE1 followed by Native-PAGE (Figure 6C; Table S8). Together, these data suggest that chloroplast glycolytic enzymes assemble into a metabolon and that this assembly physically links upper glycolysis with gluconeogenesis, PRPP biosynthesis, and thiamine biosynthesis. Such an assembly could allow the chloroplast to coordinate carbon flux with the supply of nucleotides and cofactors, and its composition provides a starting point for testing how these pathways are co-regulated.

#### RFD1 interacts with RFK2 in chloroplast riboflavin metabolism

Riboflavin, also known as vitamin B2, is synthesized in chloroplasts and serves as the precursor for the biosynthesis of chloroplast coenzymes, such as flavin mononucleotide (FMN) (Figure 6A). In our HCIP network, RFD1 (Cre12.g555951), the Chlamydomonas homolog of *E. coli* riboflavin biosynthesis enzyme RibD^120^, bidirectionally interacted with the riboflavin kinase RFK2 (Cre01.g025250) (Figure 6D), which catalyzes the phosphorylation of riboflavin to FMN^121^. These two proteins also both interacted with Cre05.g234638 (Figures 6D and 6E; Table S5), a predicted glutamine phosphoribosyl pyrophosphate amidotransferase with glutaminase and phosphoribosyltransferase domains^57,122^. Enzymes of this family catalyze the first committed step of de novo purine biosynthesis^123^, suggesting a potential link between purine metabolism and flavin biosynthesis. An AlphaFold 3 model suggests that RFD1 directly interacts with RFK2 (Figure 6F; Table S6). Together, these results identify candidate physical links between riboflavin biosynthesis, its conversion to FMN, and purine metabolism in Chlamydomonas.

### Pigment biosynthesis: cross-talk between chlorophyll, carotenoids, and heme biosynthesis pathways and identification of novel components in chlorophyll biosynthesis

Chlorophylls and carotenoids are the two major classes of photosynthetic pigments in plants that capture light energy. Chlorophyll is composed of two components: a chlorin ring and a phytol tail, while carotenoids carry a polyene chain (Figures 7A and 7B). The chlorophyll phytol tail and carotenoid polyene chain are derived from the same precursor, geranylgeranyl diphosphate (GGPP), which is synthesized from precursors produced by the methylerythritol phosphate (MEP) pathway (Figure 7C). Chlorophyll and heme also share protoporphyrin IX as the precursor for their tetrapyrrole rings, formed through a biosynthetic pathway beginning with glutamyl-tRNA. Because of the shared precursors, the biosynthesis pathways of chlorophyll, carotenoids, and heme are believed to be tightly coordinated^124–127^. However, the mechanisms underlying this coordination remain poorly understood.

**Figure 7.**
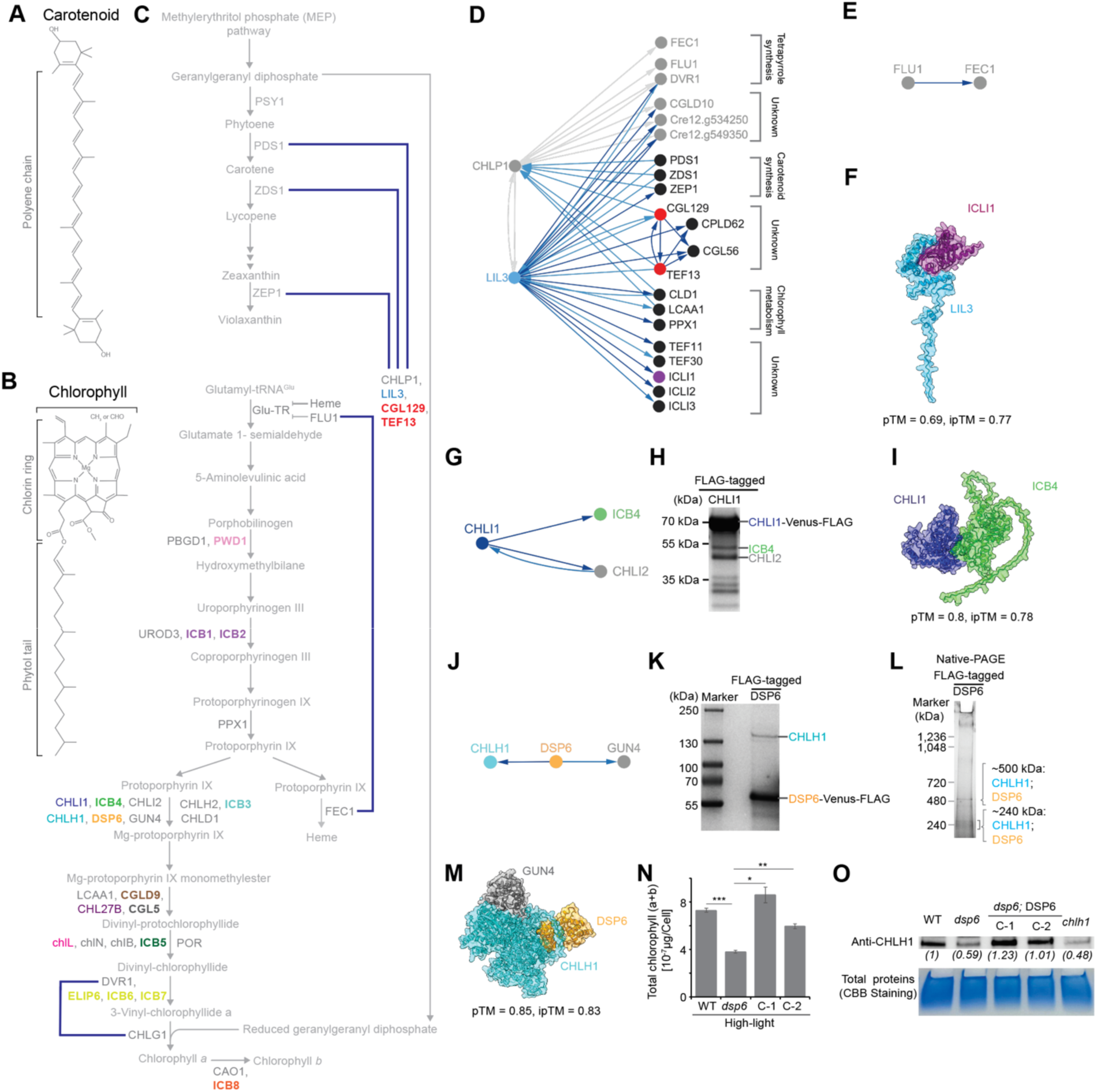
Novel components and interactions in chlorophyll, heme, and carotenoid biosynthesis. (A) A diagram of the chemical structure of Zeaxanthin, a representative of carotenoids, with the polyene chain labeled. (B) A diagram of the chemical structure of chlorophyll, with the chlorin ring and phytol tail labeled. (C) A diagram of chlorophyll, carotenoid, and heme biosynthesis highlighting newly-identified interactors and interactions. The 15 novel interactors (bold letters) and the five proteins (regular letters) with novel interactors in our dataset supported by AlphaFold 3 are labeled in color, and their color-coding profile is consistently applied throughout Figures 7 and S4. Blue thick lines indicate novel interactions identified between known proteins of chlorophyll, carotenoid, and heme biosynthesis. (D) Interaction network for CHLP1 and LIL3 (Cre03.g199535). (E) FLU1 (Cre10.g460050) interacted with FEC1 (Cre07.g339750). (F) Predicted structural binding model of ICLI1 (Cre09.g401350) and LIL3. (G) Interaction network for CHLI1 (Cre06.g306300) and ICB4 (Cre14.g609300). (H) Coomassie blue-stained SDS-PAGE of affinity-purified CHLI1 verifies its interaction with ICB4. Each labeled band was excised and analyzed by mass spectrometry to identify the corresponding protein. (I) Predicted structural binding model of CHLI1 to ICB4. (J) Interaction network for CHLH1 (Cre07.g325500) and DSP6 (Cre06.g284650). (K) Coomassie blue-stained SDS-PAGE of affinity-purified DSP6 verifies its interaction with CHLH1. Each labeled band was excised and analyzed by mass spectrometry to identify the associated proteins. (L) Coomassie blue-stained Native-PAGE of the affinity-purified DSP6 complex verifies its interaction with CHLH1. The ∼240 kDa and ∼500 kDa bands were excised and analyzed by mass spectrometry to identify their components, including significant levels of DSP6 and CHLH1. (M) Predicted structural binding model of DSP6, GUN4 (Cre05.g246800), and CHLH1. (N) Total chlorophyll content in wild-type (WT), *dsp6* mutant, and two complemented strains (C-1 and C-2) after 6 days of growth under high light (n=3). The *dsp6* mutant accumulated 51.9% of the total chlorophyll content observed in WT. Statistical testing was carried out using two-sample *t*-test. Asterisks indicate significant differences from the *dsp6* mutant. \**p* < 0.01; \*\**p* < 0.0005; \*\*\**p* < 0.00005. (O) Accumulation of CHLH1 in wild-type (WT), *dsp6* mutant, C-1, and C-2 cells under high light stress. The assay was performed in two biological replicates and numbers below the bands indicate signal intensity relative to WT for the image shown of one of the replicates. The Coomassie blue-stained total proteins confirm comparable protein loading across samples. The *chlh1* knockdown mutant (CC-4223, STAR Methods) was included as a negative control.

#### Pigment biosynthesis pathway crosstalk

In our dataset, we observed four novel protein-protein interactions between known enzymes of the chlorophyll, carotenoid, and heme pathways (Figure 7C): three between the chlorophyll biosynthesis enzyme geranylgeranyl reductase CHLP1 (Cre01.g050950) and enzymes of carotenoid biosynthesis, and one between the heme biosynthesis enzyme ferrochelatase and the chlorophyll biosynthesis regulator FLU1, described in the following paragraph. CHLP1 catalyzes the reduction of geranylgeranyl diphosphate (GGPP) to phytyl diphosphate, the first committed step toward the phytol tail of chlorophyll^128,129^, whereas phytoene synthase commits the same GGPP pool to the carotenoid pathway^130^. Because the enzymes of the two branches are thought to compete for this shared precursor^131^, CHLP1 occupies a position at which chlorophyll and carotenoid biosynthesis could be coordinated. Consistent with this idea, CHLP1 was pulled down by three enzymes that act downstream in carotenoid biosynthesis: the predicted phytoene desaturase PDS1 (Cre12.g509650), zeta-carotene desaturase ZDS1 (Cre07.g314150), and zeaxanthin epoxidase ZEP1 (Cre02.g082550) (Figures 7C and 7D). These interactions suggest two non-mutually exclusive mechanisms for coordinating the two branches. Binding of carotenoid enzymes could modulate the activity or stability of CHLP1, and thereby the fraction of GGPP committed to phytyl diphosphate, in response to the status of the carotenoid pathway. Alternatively, the enzymes could assemble into a larger complex that organizes phytol and carotenoid synthesis around a shared supply of GGPP, analogous to the interactions of GGPP synthase with enzymes of both branches in Arabidopsis^132^ and to the ORANGE proteins, which chaperone enzymes of both carotenoid and chlorophyll biosynthesis^127^. These interactions provide a molecular framework for future experiments to distinguish between these potential mechanisms for coordination of chlorophyll and carotenoid biosynthesis.

The fourth novel interaction links chlorophyll and heme biosynthesis. Flux into the shared tetrapyrrole pathway is regulated at its first committed enzyme, glutamyl-tRNA reductase (Glu-TR), by two feedback effectors: heme, the end product of the heme branch, and the FLU protein, which inhibits Glu-TR when intermediates of the chlorophyll branch accumulate^133,134^ (Figure 7C). Both effectors are also connected to the Mg-branch, the series of reactions which extends from protoporphyrin IX to chlorophyll and begins with the insertion of Mg^2+^ by Mg-chelatase. Heme-derived bilins bind GENOMES UNCOUPLED 4 (GUN4) to activate Mg-chelatase^135^, while FLU physically associates with the late Mg-branch enzymes CHL27, POR, and CHLP, potentially allowing it to sense the status of chlorophyll biosynthesis in the light^136^. The heme- and FLU-mediated feedback loops have generally been considered independent because they act through distinct regions of Glu-TR: FLU binds its C-terminus, whereas heme acts through its N-terminal regulatory domain^137,138^. However, we found that the Chlamydomonas FLU homolog FLU1 (Cre10.g460050) interacted with the chloroplast ferrochelatase FEC1 (Cre07.g339750), which catalyzes the final step of heme biosynthesis (Figure 7E). This interaction raises the possibility that the FLU-containing complex directly monitors heme production, providing a potential point of cross-talk between the two feedback pathways that regulate flux into tetrapyrrole biosynthesis in the light.

We also observed that CHLP1 interacted with and shared many interactors with LIL3 (Cre03.g199535) (Figure 7D), the Chlamydomonas homolog of an Arabidopsis light-harvesting-like protein (LIL3:1, AT4G17600). LIL3:1 stabilizes the chlorophyll biosynthesis enzymes CHLP and POR by direct interaction in Arabidopsis^139–141^. In Chlamydomonas, LIL3 forms a stable complex with CHLP1 and is required for CHLP1 accumulation and for the phytylation of chlorophyll^142^. We observed that LIL3 interacted with previously reported CHLP1 interactors DVR1, CGLD10, Cre12.g534250, and Cre12.g549350^17^. We also observed that both LIL3 and CHLP1 interacted with carotenoid biosynthesis enzymes PDS1, ZDS1, and ZEP1; chlorophyll breakdown enzyme CLD1 (Cre16.g664350), a known interactor of the Arabidopsis homolog of LIL3^143^; chlorophyll biosynthesis regulator LCAA1; and two conserved unknown proteins, CGL129 (Cre05.g233950) and TEF13 (Cre12.g550702). These results suggest that LIL3 not only interacts with CHLP1 in chlorophyll biosynthesis but is also involved in the interactions between CHLP1, chlorophyll metabolism, and carotenoid biosynthesis enzymes in Chlamydomonas.

Consistent with a broader role for LIL3, we identified many interactors for LIL3 that were not shared with CHLP1. These include the chlorophyll biosynthesis enzyme PPX1 (Cre09.g396300); poorly characterized proteins CPLD62 (Cre12.g538700), CGL56 (Cre05.g247450), TEF11 (Cre03.g145247), and TEF30 (Cre01.g031100); and three previously unnamed proteins which we named Interactors of <u>C</u>hlamydomonas <u>LI</u>L3 (ICLIs): ICLI1 (Cre09.g401350), ICLI2 (Cre01.g055350), and ICLI3 (Cre13.g573400). Among them, CPLD62 and CGL56 appear to form a sub-complex with CGL129 and TEF13, and AlphaFold 3 predicts that ICLI1 directly interacts with LIL3 (Figure 7F; Table S6). These results suggest that LIL3 functions as a broader interaction hub that coordinates multiple steps in chlorophyll metabolism in Chlamydomonas.

#### Novel components in chlorophyll biosynthesis

Following chlorophyllide a formation through the Mg branch of tetrapyrrole biosynthesis, chlorophyll synthase (CHLG) completes chlorophyll a synthesis by attaching the phytol tail ^144–146^. Despite the fact that the core enzymes in chlorophyll biosynthesis have been identified^146^, their post-translational regulatory mechanisms remain to be elucidated. In our dataset, we observed interactions of known chlorophyll pathway proteins with 15 proteins not previously known to participate in this pathway (Figures 7C, 7D, 7G–7O, and S4F–S4O). We named the eight poorly characterized proteins Interactors of <u>C</u>hlorophyll <u>B</u>iosynthesis (ICBs). Several of these interactors carry domains suggestive of regulatory functions, including a dual-specificity phosphatase domain in DSP6 and a HAD-family phosphatase domain in ICB4 (both discussed below), a nucleotide-binding CBS domain in ICB6, Sel1-like protein-protein interaction repeats in ICB2, and a light-harvesting-like domain in ELIP6, whose Arabidopsis homolog ELIP2 regulates chlorophyll synthesis^147^. Others, such as the predicted NAD(P) transhydrogenase ICB7, could supply cofactors to pathway enzymes. Together, these proteins represent candidate regulatory and biogenesis factors for the enzymes of chlorophyll biosynthesis, and they open new doors to understanding how this essential pathway is controlled.

#### Candidate regulators of Mg-chelatase

The early steps of the tetrapyrrole biosynthesis pathway are shared between chlorophyll and heme, with the two pathways branching at protoporphyrin IX (Figure 7C). In the first committed step of chlorophyll biosynthesis after the branching point, a conserved Mg-chelatase consisting of three subunits (CHLI, CHLD, and CHLH) catalyzes the insertion of Mg into protoporphyrin IX, using ATP as the driving force^148–150^. This is one of the key regulatory points that coordinate chlorophyll biosynthesis with chlorophyll breakdown^151^ and heme biosynthesis^152^. In the process, CHLI binds and hydrolyzes ATP, CHLD bridges CHLI and CHLH^153^, and CHLH binds to the substrate protoporphyrin IX and catalyzes the insertion of Mg^154^.

In our HCIP network, we observed a novel interaction between CHLI1 (Cre06.g306300) and a haloacid dehalogenase (HAD) family protein, ICB4 (Cre14.g609300) (Figure 7G). ICB4 was also independently detected by gel electrophoresis and mass spectrometry of the affinity-purified complex of FLAG-tagged CHLI1 (Figure 7H; Table S5) and predicted to directly interact with CHLI1 in an AlphaFold 3 model (Figure 7I; Table S6). In Mg-chelatase, CHLI1 is known to form a ring-shaped homohexamer^155,156^ (Figure S4A). In our model, the surface of CHLI1 that binds ICB4 overlaps with the interface between neighboring CHLI1 protomers in this ring, suggesting that ICB4 can bind CHLI1 only before it is assembled into the hexamer. Taken together with the fact that several proteins carrying a HAD domain mediate protein dephosphorylation^157^ and that Chlamydomonas CHLI1 is a phosphoprotein^158^, ICB4 may post-translationally regulate the CHLI1 monomer, rather than being a direct regulator of Mg-chelatase.

Finally, we identified a high-confidence interaction between another subunit of Mg-chelatase, CHLH1 (Cre07.g325500), and an understudied putative dual-specificity protein phosphatase DSP6 (Cre06.g284650) (Figure 7J). We validated this interaction by affinity-purifying FLAG-tagged DSP6 and identifying CHLH1 as a prominent band on denaturing-PAGE (Figure 7K; Table S5). When the same purification was separated by Native-PAGE, DSP6 and CHLH1 were among the most abundant components of two complexes of ∼240 kDa and ∼500 kDa (Figure 7L; Table S8), indicating that DSP6 associates with CHLH1 in more than one assembly. AlphaFold 3 modeling suggests that DSP6 binds to a different domain of CHLH1 than the known CHLH1 interactor, GUN4 (Cre05.g246800)^159–161^ (Figure 7M; Table S6). The interaction interface in the structural model showed that the previously reported phosphorylation site Serine 63 on CHLH1^158^ is accessible to a predicted phosphatase domain in DSP6 (Figure S4B), suggesting that DSP6 could mediate the dephosphorylation of CHLH1. Guided by this interaction, we investigated the functional impact of DSP6 on CHLH1 and found that a *dsp6* knockout mutant accumulates only 51.9% of the total chlorophyll content and only 59% of the CHLH1 protein observed in WT under high light (Figures 7N, 7O, and S4C-S4E). To confirm that these phenotypes were caused by the loss of DSP6, we introduced an untagged genomic DSP6 construct into the mutant and analyzed two independent transformants, C-1 and C-2 (STAR Methods; Figures S4C–S4E). CHLH1 returned to wild-type levels in both lines (123% and 101% of WT, respectively; Figure 7O). Chlorophyll content was fully restored in C-1 and partially restored in C-2 (Figure 7N), a difference that may reflect variation in DSP6 expression between the two independent insertion events. The rescue of both phenotypes by the DSP6 transgene establishes that they result from the loss of DSP6 rather than from a second-site mutation. Our data establish that DSP6 is required for normal CHLH1 accumulation and chlorophyll content under high light. Together, our findings identify novel components in chlorophyll biosynthesis and physical interactions suggesting cross-talk between chlorophyll, carotenoid, and heme biosynthesis, providing new avenues for dissecting the regulatory logic of these essential pathways.

## PERSPECTIVE

We present here a network of 9,200 interactions among 3,371 proteins in the model photosynthetic eukaryote *Chlamydomonas reinhardtii*, with a focus on the photosynthetic organelle, the chloroplast (Figure 1I; Table 1). This dataset builds on and complements our previously-determined localizations of 1,169 tagged proteins^17,46^ to enable inference of protein complex localizations and function. The recovery of many known protein-protein interactions and previously-identified macromolecular protein complexes, and further support from AlphaFold 3 modeling of the potential direct protein-protein interactions, underscore the quality of the dataset.

Novel interactions uncovered in the dataset open new avenues in the understanding of chloroplast pathways, including the discovery of potential regulators of ATP synthase, a novel complex of core Calvin-Benson cycle enzymes, novel interactors in photosynthetic electron transfer, a network of interacting photosystem II repair factors, a potential chloroplast glycolysis metabolon, and unexpected interactions in chlorophyll biosynthesis. The in-depth characterization of two interactors, RAIF1 and DSP6, reveals a novel regulator of chloroplast ATP synthase abundance and a novel factor required for normal accumulation of the rate-limiting enzyme CHLH1 in chlorophyll biosynthesis, providing proof of concept for leveraging the interactome generated in this study as a platform for future investigations in chloroplast biology. High- and medium-confidence interactions from this study can be explored by the research community online at https://www.chlamylibrary.org/.

Climate change and the growing global demand for food and energy create an urgent need for a deeper understanding of the fundamental biology of photosynthetic organisms. This study provides a resource that we hope will open new avenues for understanding the remaining mysteries of the chloroplast and create new opportunities for bioengineering solutions to 21st-century challenges.

## LIMITATIONS OF THE STUDY

As with any interaction dataset, our network includes false positive and false negative interactions. False positive interactions can be due to factors such as the overexpression of tagged proteins, interactions post-lysis between proteins that normally are not present in the same compartment, cross-contamination between samples, and misidentification of peptides. False negative interactions can be due to factors such as low expression of the bait and/or prey, dissociation of weak interactions, limited sensitivity of the mass spectrometer, and misidentification of peptides. We also note that AlphaFold predictions, even those with high-confidence modeling scores, may be inaccurate. Additional verification of each protein-protein interaction using an orthogonal approach is strongly recommended for future follow-up studies. We also note that some proteins may have different interaction partners under growth conditions other than the ones used here.

## SUPPLEMENTAL INFORMATION

Supplemental Information includes four figures and eight tables.

## AUTHOR CONTRIBUTIONS

L.W. and M.C.J. conceived the project. L.W., E.R.S., and L.D.H. performed immunoprecipitation and prepared the samples for mass spectrometry analysis. S.K. and H.H.S. conducted the mass spectrometry. S.K.S., H.W., and L.W. conducted statistical analysis of the data. L.W. conducted the prediction of protein structure. L.W., S.K.S., and M.L. performed mutant characterization. M.L. performed the immunoblotting assay and chlorophyll content measurement. S.K.S. conducted Native-PAGE and whole-cell proteomics assays. W.P. predicted the protein localizations. A.L. provided early access to mutant strains. M.H.C., S.K.S., L.W., and M.C.J. built the website to share the data and materials. All authors analyzed the data. L.W., S.K.S., and M.C.J. wrote the manuscript with input from all authors.

## ACKNOWLEDGMENTS

We thank the Princeton University Proteomics Core Facility, the LSI Proteomics Core Facility, and the EOHSI Proteomics Core at Rutgers University (S10 grant: 1S10OD036226-01) for instrumentation support; Princeton Institute for Computational Science and Engineering for providing research computing resources; Aastha Garde, Sabrina Ergun, Ashwani Rai, Eric Franklin, and Olivier Vallon for helpful discussions; Cole Pacini for technical support; Felix Keber for whole-cell proteomics support; Marie Bao, as part of Life Science Editors, for help with editing the manuscript. We thank the Chlamydomonas Resource Center, which is funded by NSF, for maintaining the strains used in this study. This material is based upon work supported by the Howard Hughes Medical Institute; U.S. Department of Energy, Office of Science, Office of Biological and Environmental Research Award Number DE-SC0020195; HHMI/Simons Foundation grant 55108535; National Science Foundation grant MCB-1914989; National Science Foundation Graduate Research Fellowship Program under Grant No. DGE-2444107; and startup funds from Northeastern University. Any opinions, findings, and conclusions or recommendations expressed in this material are those of the author(s) and do not necessarily reflect the views of the National Science Foundation. This article is subject to HHMI’s Immediate Access to Research policy, which requires that this article be made publicly available as initial and revised preprints deposited on a designated preprint server under a CC BY 4.0 license.

## DECLARATION OF INTERESTS

The authors declare no competing interests.

## STAR«METHODS

### KEY RESOURCES TABLE

| REAGENT or RESOURCE | SOURCE | IDENTIFIER |
|---|---|---|
| Chemicals, Peptides, and Recombinant proteins |  |  |
| Digitonin, Water soluble | Research Products International | Cat# 11024-24-1 |
| cOmplete, EDTA-free Protease inhibitor | Roche | Cat# 5056489001 |
| Halt Protease and Phosphatase Inhibitor Cocktail | Thermo Scientific | Cat# 78440 |
| Anti-FLAG M2 Magnetic Beads | Sigma-Aldrich | Cat# M8823 |
| 3×FLAG peptide | Sigma-Aldrich | Cat# F4799 |
| 4×Laemmli sample buffer | Bio-Rad | Cat# 1610747 |
| 4-15% Criterion TGX Precast Midi Protein Gel | Bio-Rad | Cat# 5671084 |
| 4-15% Criterion TGX Precast Mini Protein Gel | Bio-Rad | Cat# 4561083 |
| Native-PAGE 3 to 12%, Bis-Tris, 1.0 mm, Mini Protein Gel, 10-well | Invitrogen | Cat# BN1001BOX |
| Native-PAGE Cathode Buffer Additive (20X) | Invitrogen | Cat# BN2001 |
| Native-PAGE Running Buffer (20X) | Invitrogen | Cat# BN2002 |
| Native-PAGE Sample Prep Kit | Invitrogen | Cat# BN2008 |
| NativeMark Unstained Protein Standard | Invitrogen | Cat# LC0725 |
| InstantBlue Coomassie Protein Stain | Abcam | Cat# ab119211 |
| Trans-Blot Turbo Mini Nitrocellulose membrane | Bio-Rad | Cat# 1704158EDU |
| Non-fat Dry Milk | LabScientific | Cat# M0841 |
| Tween 20 | Sigma-Aldrich | Cat# P7949 |
| Clarity Western ECL Substrate | Bio-Rad | Cat# 1705060 |
| DL-Dithiothreitol | Sigma-Aldrich | Cat# D0632 |
| EZBlue Gel Staining Reagent | Sigma-Aldrich | Cat# G1041 |
| Pierce BCA Protein Assay Kit | Thermo Scientific | Cat# 23225 |
| Pierce Trypsin protease, Pierce MS grade | Thermo Scientific | Cat# 90059 |
| Trypsin Gold, Mass Spectrometry Grade | Promega | Cat# V5280 |
| Anti-CHLH1 | PhytoAB | Cat# PHY5508S |
| Horseradish Peroxidase-conjugated Goat Anti-rabbit IgG | Invitrogen | Cat# 31460 |
| Experimental Models: Organisms/Strains |  |  |
| Chlamydomonas strains expressing tagged proteins listed in Table S1 | Mackinder et al.<sup>46</sup>; Wang et al.<sup>17</sup> | https://www.chlamycollection.org/ |
| CC-5415 nit1 agg1 mt+ | Pazour et al.<sup>162</sup>; Lunardon et al.<sup>163</sup> | https://www.chlamycollection.org/ |
| *raif1* mutant (CLIP2.004637) | Lunardon et al.<sup>163</sup> | https://www.chlamycollection.org/ |
| *dsp6* mutant (CLIP2.015001) | Lunardon et al.<sup>163</sup> | https://www.chlamycollection.org/ |
| CC-4223 chlH-1 mt<sup>+</sup> | Von Gromoff et al.<sup>164</sup> | https://www.chlamycollection.org/ |
| Software and Algorithms |  |  |
| Thermo Proteome Discoverer 2.5 | Thermo Scientific | Cat# OPTON-30945 |
| Scaffold 5 | Proteome Software | https://www.proteomesoftware.com/products/scaffold-5 |
| AlphaFold 3 | Google DeepMind | https://alphafoldserver.com/ |
| MaxQuant | Tyanova et al.<sup>165</sup> | https://www.maxquant.org/ |
| SAINT | Choi et al.<sup>166</sup> | https://saint-apms.sourceforge.net/Main.html |
| TMHMM 2.0 | DTU Health Tech | https://services.healthtech.dtu.dk/services/TMHMM-2.0/ |
| Fiji | Schindelin et al.<sup>167</sup> | https://imagej.net/software/fiji/downloads |
| ChimeraX | UCSF | https://www.cgl.ucsf.edu/chimerax/ |
| Others |  |  |
| Kontes Duall #22 homogenizer | Kimble | Cat# KT885450-0022 |
| Avanti J-26X with 8.1000 rotor | Beckman Coulter | N/A |
| Repad 96-long | Singer Instruments | Cat# REP-001 |
| NEPA 21 electroporator | NEPAGENE | NEPA 21 |
| Trans-Blot Turbo Transfer System | Bio-Rad | Cat#1704150EDU |
| Cryomill | Retsch | Part NO. 20.749.0001 |
| Singer Rotor HAD | Singer Instruments | Cat# ROT-001 |

### CONTACT FOR REAGENT AND RESOURCE SHARING

Further information and requests for resources and reagents should be directed to and will be fulfilled by the Lead Contact, Martin C. Jonikas

### EXPERIMENTAL MODEL AND SUBJECT DETAILS

#### Strains and culture conditions

All Venus-FLAG-tagged strains used in this study were generated in wild-type CC-4533 (cMJ030) in previous studies^17,46^. Mutants *raif1* and *dsp6* were collected from the CLIP2 mutant library^163^, generated in the background strain CC-5415^162^. All strains were maintained on Tris-acetate-phosphate (TAP) solid medium with 1.5% agar at 22 °C under dim light (<10 μmol photons m^−2^ s^−1^). All media used revised trace element solution^168^.

### METHOD DETAILS

#### Affinity Purification and Mass Spectrometry

Immunoprecipitation and mass spectrometry of each Venus-3×FLAG tagged strain were performed as described previously^17^. Figure 1A was created in BioRender (BioRender.com/g56e075).

Specifically, each affinity purification-mass spectrometry (AP-MS) experiment was performed twice from independently grown samples of the same strain. Cells expressing Venus-3×FLAG-tagged proteins were pre-cultured in 50 mL TAP medium with 5 μg mL^-1^ paromomycin until the cell density reached ∼2-4 ×10^6^ cells mL^-1^. Then, cells were harvested by centrifugation at 1,000 g for 5 min, and the pellets were suspended in 1,000 mL TP liquid medium. Cells were grown with air bubbling and constant stirring at 210 RPM under 150 μmol photons m^−2^ s^−1^ light until the cell density reached ∼2-4 ×10^6^ cells mL^-1^. Cells were collected by centrifugation at 3,000 g for 4 min in an Avanti J-26X centrifuge with an 8.1000 rotor (Beckman) at 4 °C. The pellets were washed in 35 mL ice-cold washing buffer (25 mM HEPES, 25 mM KOAc, 1 mM Mg(OAc)_2_, 0.5 mM CaCl_2_, 100 mM Sorbitol, 1 mM NaF, 0.3 mM Na_3_VO_4_, and cOmplete EDTA-free protease inhibitor (1 tablet/500 mL)) and then resuspended in a 1:1 (v/w) ratio of ice-cold 2×IP buffer (50 mM HEPES, 50 mM KOAc, 2 mM Mg(OAc)_2_, 1 mM CaCl_2_, 200 mM Sorbitol, 1mM NaF, 0.3 mM Na_3_VO_4_, and cOmplete EDTA-free protease inhibitor (1 tablet/50 mL)). 3 mL cell slurry was immediately added to liquid nitrogen to form small popcorn pellets, which were stored at -80 °C until needed. Cells were lysed by cryogenic grinding using a Cryomill (Retsch) at a frequency of 25 oscillations per second for 20 min. The ground powder was defrosted on ice for 45 min and dounced 25 times on ice with a Kontes Duall #22 homogenizer (Kimble). 1 mL of homogenized cells from each sample was used for the following processes. Membrane proteins were solubilized by incrementally adding an equal volume of ice-cold 1×IP buffer plus 2% digitonin (RPI) followed by an incubation of 45 min with nutation at 4 °C. The cell debris was removed by spinning at 12,700 g for 30 min at 4°C. The supernatant was then mixed with 50 μL anti-3×FLAG magnetic beads (Sigma-Aldrich), which had been previously washed sequentially with 1×IP buffer 3 times and 1×IP buffer plus 0.1% digitonin 2 times. The mixture was incubated with nutation at 4 °C for 1.5 hr, followed by the removal of supernatant. The beads were washed 4 times with 1×IP buffer plus 0.1% digitonin, followed by a 30 min competitive elution with 40 μL of 1×IP buffer plus 0.25% digitonin and 2 μg/μL 3×FLAG peptide (Sigma-Aldrich). After elution, 30 μL protein samples were mixed with 9.75 μL 4×SDS-PAGE buffer (Bio-Rad) containing 100 mM DTT (Sigma-Aldrich), followed by denaturation by heating at 70 °C for 10 min. Then, 33 μL of denatured protein sample was loaded into a well of a 4-15% Criterion TGX Precast Midi Protein Gel (Bio-Rad) for electrophoresis at 50 V for 40 min, until the protein front moved ∼2.5 cm. ∼2.0 cm gel slice containing target proteins with molecular weight ≥ 10 kDa (to exclude the 3xFLAG peptide) were excised and stored at 4 °C until processing for in-gel digestion. Samples were loaded in every other well to decrease cross-contamination from samples in neighboring wells. To further avoid carry-over contamination of mass spectrometry and contamination from sequential samples, we performed two biological replicates of AP-MS and changed the order of samples in the two biological replicates.

In-gel digestion of protein bands using trypsin was performed as previously described ^169^. Trypsin-digested samples were dried completely in a SpeedVac and resuspended with 20 μL of 0.1% formic acid pH 3 in water. 2 μL (∼ 360 ng) was injected per run using an Easy-nLC 1,200 UPLC system. Samples were loaded directly onto a 15 cm long, 75 μm inner diameter nanocapillary column packed with 1.9 μm C18-AQ resin (Dr. Maisch, Germany) mated to a metal emitter in-line with an Orbitrap Fusion Lumos (Thermo Scientific, USA). The column temperature was set at 45 °C, and a 30-minute gradient method with a flow of 300 nL per minute was used. The mass spectrometer was operated in data-dependent mode with a 120,000-resolution MS1 scan (positive mode, profile data type, AGC gain of 4e5, maximum injection time of 54 s, and mass range of 375-1,500 m/z) in the Orbitrap followed by HCD fragmentation in ion trap with 35% collision energy. A dynamic exclusion list was invoked to exclude previously sequenced peptides for 60 s, and a maximum cycle time of three seconds was used. Peptides were isolated for fragmentation using the quadrupole (1.2 m/z isolation window). The ion trap was operated in Rapid mode.

#### Mass Spectrometry analysis of the protein bands

30 μL protein samples eluted from the affinity purification pipeline were mixed with 9.75 μL 4×SDS-PAGE buffer (Bio-Rad) containing 100 mM DTT (Sigma-Aldrich) followed by denaturation by heating at 70 °C for 10 min. Then, each 33 μL denatured protein sample was loaded into a well of a 4-15% Criterion TGX Precast Midi Protein Gel (BioRad) for electrophoresis at 250 V for 60 min until the blue dye front reached the bottom of the gel. To visualize the protein bands, gels were stained by incubation with EZBlue staining buffer (Sigma-Aldrich) for 15 min, followed by rinsing with ddH_2_O overnight to get rid of the non-specific staining. Each protein band of the target protein with the expected molecular weight was excised and stored at 4 °C. These gel slices were analyzed as described previously^170^ by the Taplin Mass Spectrometry facility at Harvard Medical School. The peptide sequences of target proteins identified by mass spectrometry analysis are available in Table S5.

Regarding the Native-PAGE assay of the protein complexes, co-immunoprecipitation was performed with Venus-3xFLAG-tagged strains as described in the “Affinity Purification and Mass Spectrometry” section, with the exception that competitive elution was instead performed with 50 μL of 1×IP buffer without sorbitol plus 2 μg/μL 3×FLAG peptide. These samples (21 μL co-IP sample + 7 μL 4X sample buffer + 1 uL G-250 additive (Invitrogen)) were then run on a Native-PAGE 3 to 12% gel (Invitrogen). The gel was stained with InstantBlue Coomassie Protein Stain (Abcam) overnight at 4°C, then washed in ddH_2_O for 1 hour at 4°C to remove non-specific staining. Bands were cut with new razors and stored in Milli-Q water at 4°C. They were then washed 3 times for 20 minutes each with 600 RPM shaking in a destaining solution of 30% ethanol and 7% acetic acid in Milli-Q water, then washed with 1 mL Milli-Q water and stored in Milli-Q water at 4°C.

Gel slices were analyzed by the Environmental and Occupational Health Sciences Institute (EOHSI) Proteomics Core at Rutgers University with the following methods. Coomassie-stained gel bands were reduced with 10 mM DTT for 30 min at 60°C, alkylated with 20 mM iodoacetamide for 45 min at room temperature in the dark, and digested overnight with 0.2 µg Pierce trypsin protease (Thermo Scientific) at 37°C. Peptides were extracted twice with 5% formic acid in 60% acetonitrile and dried under vacuum. Peptides were analyzed by nanoLC-MS/MS (Neo-Vanquish, ThermoFisher) interfaced with TimsTOF HT (Bruker). Samples were directly loaded onto a PepSep 100, 75umx25cm (Bruker) and fractionated at 300 nl/min using a segmented linear gradient 2-12% B in 10 min (where A: 0.2% formic acid, and B: 0.2% formic acid, in acetonitrile), 12-32%B in 15 min.

Data-dependent acquisition-parallel accumulation–serial fragmentation (DDA-PASEF) was performed with one PASEF ramp for MS1 scan and 4 PASEF ramps for MS2. Ion mobility range was set to 0.7–1.3 1/K0. The accumulation and ramp time were both set to 100 ms, resulting in scan rate of 9.42 Hz. MS1 scan range was set at *m/z* 100–1700. Precursors with a target intensity of 10,000 (intensity threshold = 1,000) were selected for fragmentation. Each precursor was fragmented once and then dynamically excluded for 0.4 min. Collision energy was applied as a linear function of ion mobility, ranging from 20 eV at 0.6 1/K0 to 59 eV at 1.6 1/K0. A polygon filter was used to exclude most of the singly charged precursor ions.

The DDA_MS data were analyzed using MSFragger within FragPipe (V22.0)^171^ against a custom FASTA file appended with decoy database and contaminant sequences automatically generated in FragPipe. A basic workflow template in FragPipe was used for the database search: precursor and fragment mass tolerances were set to ±20 ppm; carbamidomethylation of cysteine was set as a fixed modification and oxidation of methionine as a variable modification. Protease specificity was set to strict trypsin (cleavage C-terminal to R/K, unless followed by P), with up to 2 missed cleavages allowed. Results were filtered to 1% FDR at both the peptide and protein level.

#### Mutant complementation assay and spotting test

Both the *raif1* and *dsp6* mutants were obtained from the CLIP2 mutant library^163^, and their insertion sites were verified by PCR (Figures S3E, S3F, S4C, and S4D). For complementation of the *raif1* mutant, the previously generated pLM005-Cre03.g167400 (RAIF1)-Venus-3×FLAG construct^17^ was used. For complementation of the *dsp6* mutant, the genomic sequence of *DSP6*, together with its native 3′ UTR, was amplified using the indicated primer sets (5’-ATGCAGACGTTGAATCATCCAGC-3’ and 5’-AGCGAGTACTATTATTTTGCAGGTG-3’) and cloned into a modified pLM005 vector lacking the Venus-3×FLAG tag. The resulting constructs were introduced into their corresponding mutant strains by electroporation using a NEPA21 electroporator (NEPAGENE). Transformants were selected on TAP agar plates containing 20 μg·mL⁻¹ paromomycin, and positive colonies were verified by colony PCR.

Verified complemented strains were subsequently subjected to spot growth assays with wild-type (CC-5415) and the corresponding mutant strains. For the RAIF1 complementation assay, cells were precultured in TAP liquid medium in 96-well microtiter plates under 120 μmol photons·m^−2^·s^−1^ for 2 days until they reached logarithmic phase. The TAP medium was then replaced with TP medium, and cells were diluted to a density of 6 ×10^5^ cells mL^-1^ and spotted onto TAP or TP agar plates for growth under the indicated conditions. For the DSP6 spotting assay, cells were transferred directly from TAP agar plates to a TP agar plate and a TAP agar plate using Repad 96-long (Singer Instruments). The TP plate was incubated at 120 μmol photons m^−2^·s^−1^ for 4 days, then at 600 μmol photons m^−2^·s^−1^ for 6 days, while the TAP plate was incubated in the dark for 10 days.

#### Chlorophyll content measurement

Cells were cultured using the same procedure as the DSP6 high-light spotting assay. Then, cells were collected from the plates and suspended in TP liquid medium with vortexing. Cell number was measured, then the sample was spun to pellet cells and the supernatant was removed. Chlorophyll was extracted from the fresh cell pellets using 99.9% (v/v) ethanol, and chlorophyll concentrations were calculated from absorbance values at 649 and 665 nm, according to the previous reference^172^.

#### Whole-cell proteomics assay

The *raif1* mutant, its complemented strain *raif1*; RAIF1-Venus, and the corresponding WT strain (CC-5415) were pre-cultured in 50 mL TAP medium until cell density reached ∼1-4 ×10^6^ cells mL^-1^. Then, cells were harvested by centrifugation at 600 g for 5 min, and the pellets were suspended in 50 mL TAP liquid medium with a target density of 0.5 ×10^6^ cells mL^-1^. These cultures were then grown in the dark (covered in foil) with 120 RPM shaking for 24 hours. Cells equivalent to 50 mL of 1 ×10^6^ cells mL^-1^ were collected by centrifugation at 600 g for 5 min at 4°C, then washed with 5 mL TAP medium and re-collected, then the pellet was suspended in 5 mL TAP medium. This was aliquoted into 1 mL samples and centrifuged at 2,000 g for 5 minutes at 4°C. The supernatant was removed by pipetting, and the samples were immediately flash-frozen with liquid nitrogen and stored at -80°C.

Two replicate samples for each strain were sent to the LSI Proteomics Core Facility for whole-cell proteomics analysis with the following methods. Samples were disrupted in 20 mM HEPES (pH 7.2) by two 8-s sonication pulses at 60% amplitude with a Branson saddle sonicator. Protein concentrations were determined using a reducing agent–compatible bicinchoninic acid assay (Pierce), after which the samples were adjusted to a common protein concentration. Reduction was carried out with 5 mM dithiothreitol (DTT) for 20 min at 60 °C. Samples were allowed to cool to room temperature before cysteines were alkylated with 20 mM N-ethylmaleimide (NEM) for 20 min; unreacted NEM was subsequently quenched with 10 mM DTT. Protein cleanup was performed using a modified SP3 workflow^173^ with equal amounts of Sera-Mag SpeedBead carboxylate-modified E3 and E7 magnetic particles (Cytiva; catalog nos. 65152105050250 and 45152105050250). Ethanol was added to a final concentration of 60% (v/v), and proteins were allowed to bind to the beads for 1 h. The beads were then washed four times with 80% (v/v) ethanol. For the first digestion step, bead-associated proteins were incubated overnight at 24 °C with LysC (20 ng µL^-1^; Wako) in 2 M guanidine hydrochloride and 10 mM EPPS (pH 8.5) under agitation. The samples were next diluted fourfold with 10 mM EPPS and subjected to a second overnight digestion at 37 °C using LysC (20 ng µL^-1^; Wako) together with trypsin (10 ng µL^-1^; Promega). Peptides were vacuum-dried, reconstituted in 100 µL of 5% phosphoric acid, and desalted on Pierce C18 tips as described for C18 tip-based peptide cleanup^174^.

Peptide samples were analyzed by direct injection on a Vanquish Neo UHPLC coupled to an Orbitrap Astral mass spectrometer (Thermo Fisher Scientific). Chromatographic separation was performed at 350 nL min^-1^ on an Aurora Ultimate C18 column (25 cm × 75 µm inner diameter, 1.7-µm particles, 120-Å pore size; IonOpticks) maintained at 60 °C. Mobile phase A was water and mobile phase B was acetonitrile; both contained 0.1% formic acid and 2% DMSO. Over the 70-min method, B was increased from 2% to 4.8% during the first 5 min, then to 26.4% by 55 min and to 98% by 65 min. Positive-mode nano-electrospray ionization was operated at 2.0 kV, with the ion-transfer tube held at 290 °C. Orbitrap MS1 scans were acquired from m/z 380–980 at 240,000 resolution using a normalized AGC target of 500% and a 5-ms maximum injection time. For DIA, MS/MS spectra were collected in the Astral analyzer using 300 nonoverlapping, placement-optimized 2-Th isolation windows covering precursor m/z 380–980. Precursors were fragmented by higher-energy collisional dissociation at a normalized collision energy of 25. Fragment ions were measured over m/z 150–2000 with a normalized AGC target of 500% and a maximum injection time of 3 ms.

Raw DIA data were analyzed using DIA-NN v2.3.1 Academia^175^. Six DIA runs were searched against a precomputed, in silico-predicted spectral library based on the *Chlamydomonas reinhardtii* CC-4532 v6.1 primary-transcript protein database from Phytozome (CreinhardtiiCC_4532_707_v6.1.protein_primaryTranscriptOnly.fa.gz) supplemented with common contaminants. DIA-NN was run using a two-pass workflow with match-between-runs enabled. An initial search generated a DIA-derived empirical spectral library with aligned retention times, which was subsequently used to reanalyze all runs. Searches assumed Trypsin/P digestion with up to one missed cleavage, fixed N-ethylmaleimide modification of cysteine, and variable methionine oxidation. Peptide quantification was performed using the high-accuracy QuantUMS mode^176^. Precursor identifications were filtered at a 1% false discovery rate, and protein inference was based on proteotypic peptides, with protein groups retained at a 1% global q-value.

Mass-spectrometry proteomics data are available through the ProteomeXchange Consortium via the PRIDE partner repository under accession PXD086945^177,178^.

This DIA-NN-processed data was then analyzed using the limma package in R^179^. Identified contaminant proteins were excluded from this analysis. Two-sample *t*-tests were performed using the lmFit function in limma to compare the proteomes of *raif1* to two different controls: WT (CC-5415) and the *raif1*; RAIF1-Venus complemented line. First, proteins with blanks or values of 0 for any *raif1* or control replicates were removed (these instances are marked “N/A” in the statistics sections of Table S7). Then, the raw intensities were log2 transformed. The eBayes function in limma was used to apply empirical Bayes smoothing to the standard error^180^. The Benjamini-Hochberg (BH) procedure was applied to adjust the p-values to control the false discovery rate^181^ using the topTable function in limma. These BH-adjusted p-values were used to create volcano plots using the volcanoplot function in limma.

#### Immunoblotting analysis

Cells were suspended in 1X TBS buffer with Halt Protease and Phosphatase Inhibitor Cocktail (Thermo Scientific). Total protein was extracted by sonication followed by centrifugation at 600 g for 1 min to remove unbroken cells. Protein concentration was measured using Pierce BCA Protein Assay Kit (Thermo Scientific). 5 µg total protein was mixed with 4x Laemmli Sample Buffer (Bio-Rad) containing 100 mM DTT (Sigma-Aldrich), followed by denaturation by heating at 70 °C for 10 min. Then, the denatured protein sample was loaded into a well of a 4-15% Criterion TGX Precast Protein Gel (Bio-Rad) for electrophoresis at 0.06 A for 60 min, until the protein front reached the bottom of the gel. Next, proteins were transferred to a Trans-Blot Turbo Mini nitrocellulose membrane (Bio-Rad) using a Trans-Blot Turbo transfer System (Bio-Rad). Membranes were blocked with 5% (w/v) Non-fat Dry Milk (LabScientific) in TBS-T buffer, which contained 0.1% (v/v) Tween 20 (Sigma-Aldrich). Blocked membranes were then washed with TBS-T and treated with anti-CHLH1 (1:1,000 dilution) (PhytoAB) at 4 °C overnight. To recognize the primary antibody, a horseradish peroxidase-conjugated goat anti-rabbit IgG (Invitrogen) was used at a dilution of 1:10,000. The protein bands were visualized using Clarity Western ECL Substrate (Bio-Rad). Band intensity was quantified in Fiji^167^.

#### Protein localization prediction of the Chlamydomonas proteome V6.1

We downloaded the Chlamydomonas proteome V6.1 from Phytozome (https://phytozome-next.jgi.doe.gov/info/CreinhardtiiCC_4532_v6_1, genome version 6.1) and then predicted the protein localization of all proteins using the protein localization classifier PB-Chlamy, as described previously^17^. By comparison, 95.5% of proteins in V6.1 showed consistent localization prediction with that in the old version, V5.6, which we conducted previously (Table S3).

#### Protein structural interaction modeling using AlphaFold 3 prediction

We obtained the peptide sequences of proteins of interest from the Chlamydomonas proteome V6.1 (https://phytozome-next.jgi.doe.gov). We then predicted their chloroplast transit peptides using TargetP (https://services.healthtech.dtu.dk/services/TargetP-2.0/). Using the peptide sequence without chloroplast transit peptides for nucleus-encoded proteins, we predicted the protein structures and interaction models using AlphaFold 3 (https://alphafoldserver.com/). All the peptide sequences used for AlphaFold 3 modeling are available in Table S6, and all the three-dimensional protein structures predicted by AlphaFold 3 are available at https://www.chlamylibrary.org/allTaggedStrains.

### QUANTIFICATION AND STATISTICAL ANALYSIS

#### Peptide identification

Peptides were identified using a pipeline combining Proteome Discoverer 2.5.0 suite (Thermo Scientific, USA) with Scaffold (version Scaffold 5.1.0, Proteome Software Inc., Portland, OR) as described previously^17^, with the following difference: in this study, files were searched against the Chlamydomonas proteome V6.1.

#### Calculating WD-scores and *Z*-scores

In this study, we included our previously published MS data of 67 bait proteins^17^ as a positive control. WD-score quantifies each interaction based on the prey protein’s abundance, specificity, reproducibility, and peak prominence, while the *Z*-score statistically assesses the deviation of the prey protein’s abundance with a particular bait from the mean abundance of the prey across all baits, which is closely associated with the protein’s abundance and peak prominence. Peak prominence indicates the prominence of the prey protein’s abundance with a particular bait related to all of the abundances for that prey across all baits. The WD-scores and *Z*-scores of MS data were calculated by applying these two algorithms to the spectral counts of peptides for each detected protein (prey protein) as previously described^47^. The spectral counts output of 2,216 samples (bait proteins) from Scaffold analyses of 77 batches were combined into a single spreadsheet in chronological order. For prey proteins with more than one isoform (same CreID but different transcript ID) detected in our study, we considered the spectral counts of isoforms deriving from the same prey by combining them together. We designed a Python script to analyze this large-scale dataset, determine the thresholds for high- and medium-confidence interactions, and evaluate the localization match percentage. First, we generated a stats table containing all the bait and prey proteins as below,

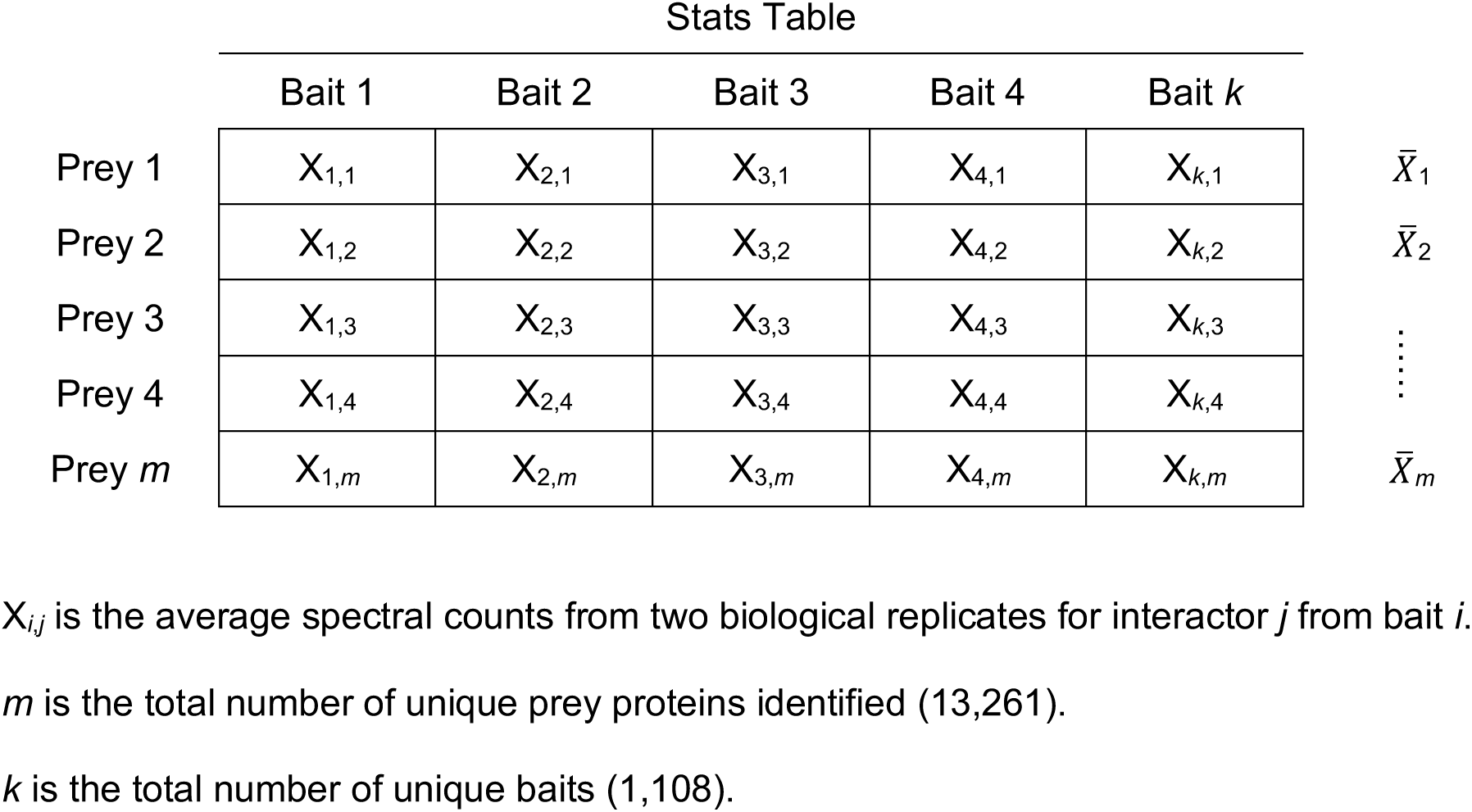

|  | Bait 1 | Bait 2 | Bait 3 | Bait 4 | Bait *k* |  |
|---|---|---|---|---|---|---|
| Prey 1 | X<sub>1,1</sub> | X<sub>2,1</sub> | X<sub>3,1</sub> | X<sub>4,1</sub> | X<sub>*k*,1</sub> | *X̄*<sub>1</sub> |
| Prey 2 | X<sub>1,2</sub> | X<sub>2,2</sub> | X<sub>3,2</sub> | X<sub>4,2</sub> | X<sub>*k*,2</sub> | *X̄*<sub>2</sub> |
| Prey 3 | X<sub>1,3</sub> | X<sub>2,3</sub> | X<sub>3,3</sub> | X<sub>4,3</sub> | X<sub>*k*,3</sub> | ⋮ |
| Prey 4 | X<sub>1,4</sub> | X<sub>2,4</sub> | X<sub>3,4</sub> | X<sub>4,4</sub> | X<sub>*k*,4</sub> | ⋮ |
| Prey *m* | X<sub>1,*m*</sub> | X<sub>2,*m*</sub> | X<sub>3,*m*</sub> | X<sub>4,*m*</sub> | X<sub>*k*,*m*</sub> | *X̄*<sub>*m*</sub> |

X<sub>*i*,*j*</sub> is the average spectral counts from two biological replicates for interactor *j* from bait *i*.
*m* is the total number of unique prey proteins identified (13,261).
*k* is the total number of unique baits (1,108).

We calculated the WD scores and *Z*-scores using the equations^47^ below,

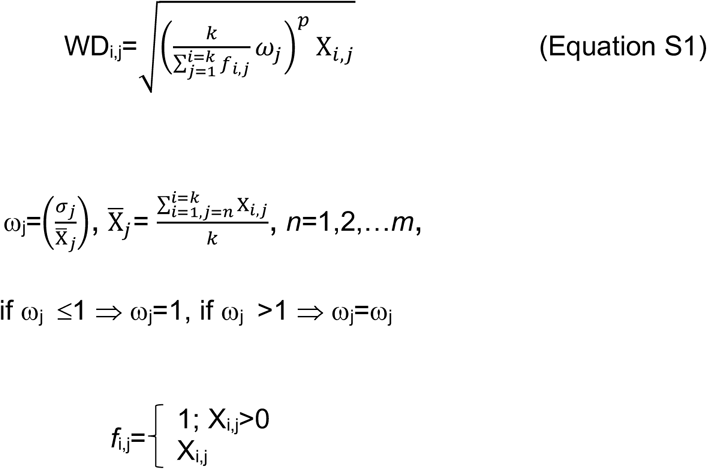

*p* is the number of replicates runs in which the interactor is present *f_i,j_*.

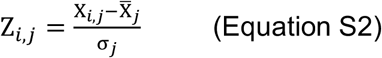

Prior to calculating WD-scores and *Z*-scores, we applied a contamination flagging algorithm on the whole dataset to identify potential cross-contamination between samples. We considered two possible reasons for cross-contamination: (1) drift between neighbor wells during SDS-PAGE gel loading and (2) incomplete removal of a protein from the previous run on the mass spectrometry instrument. Specifically, for each prey row, we identified local maxima with at least four spectral counts as potential sources of contamination. For each local maximum, the number of neighbors to the right that could be flagged was determined based on the exponential decay curve with the local maximum spectral count value as the initial point and a decay constant of 1.4. The decay constant was determined based on four examples of suspected cross-contamination. Moving left to right in the row (corresponding to the chronological order in which experiments were performed), each of these neighbors was checked to ensure they were run consecutively on mass spectrometry. Only the prey with spectral counts equal to or less than half of that of their left neighbor was flagged as possibly contaminated. If zero was reached at any point, flagging to the right ended. Because the drifting of protein samples between neighbor wells could happen in both directions, we also applied the same algorithm from right to left for samples that were run on the same SDS-PAGE gel. We then combined the two replicates for each interaction in the following way: interactions with nonzero spectral counts in only one replicate were flagged for possible contamination if the nonzero replicate was flagged, while interactions with two replicates with nonzero spectral counts were flagged only if both replicates were flagged. Flagged interactions are denoted with a negative sign on the WD-score and % Localization Match in Tables S2 and S4. However, this negative sign was not taken into account when considering LM% cut-offs, such as when designating the HCIPs and MCIPs.

#### Determination of high- and medium-confidence interactions

We introduced a localization match percentage (LM%) in our dataset to evaluate the data quality (Figures 1D and S1D). LM% is defined as the percentage of the agreement of the bait experimental localization with the prey predicted localization, excluding interactions in which either the bait or prey localization did not include the chloroplast, mitochondria, and/or secretory pathway which are the only specific compartments included in the PB-Chlamy classifier.

Defining cutoffs of the WD-score and *Z*-score is crucial in determining the high- and medium-confidence interactions. Our previous pilot experiments have suggested that the interactions with the top 3.7-3.78% nonzero WD-scores are likely high-confidence^17,46^. Thus, we first set our WD cutoff at 3.78% of all the interactions in our dataset, which corresponds to a WD cutoff of 35, with 25,330 interactions above the threshold (Table S2). At this cutoff, two-replicate interactions achieve a sharp increase in LM%, from below 60% with no cutoff to over 80% with WD>35 (Figure S1F). When we set the WD threshold at 140, we observed a dramatic escalation of LM% to 84% for one-replicate interactions, and the LM% of two-replicate interactions started reaching its peak at 91% (Figure S1F), suggesting that the interactions with WD-score above 140 are more reliable. These observations prompted us to set two layers of cutoffs for the WD-score. Additionally, to determine the cutoff of the *Z*-score, we plotted the *Z*-score of the whole dataset against LM% (Figure S1G) in which 89% LM is observed for the two-replicate interactions when we set the threshold of *Z* > 8, more stringent than the *Z* > 5 threshold used in several previous large-scale AP-MS studies^48,49^. This rationale led to an observation of 42,870 interactions above the *Z*-score threshold. Taken together, we defined 35 and 140 as two layers of cutoffs for the WD-score and 8 as the cutoff for the *Z*-score in our dataset.

To determine the confidence of protein-protein interactions, we developed a stringent strategy of combining the appearance of each interaction in replicates, the cutoffs of WD-score and Z-score, and LM% (Figures 1C and 1D). First, we separated the dataset into two divisions (Figure 1E): interactions detected in only one replicate (R1) or two replicates (R2) because the interactions detected in two replicates displayed a considerably higher LM% than those with a single replicate in both WD and Z-score (Figures S1F and S1G). Applying the cutoffs of WD-score and Z-score further separated the dataset into 12 groups, of which 8 exhibited an LM% higher than 70%. The most outstanding LM (100% > LM ≥ 80%) came from the groups of 3,356 two-replicate interactions with WD ≥ 140 and groups of 1,428 interactions with Z ≥ 8, WD < 35, R2; Z ≥ 8, WD ≥ 140, R1; Z ≥ 8, 140 > WD ≥ 35, R2; and Z < 8, WD ≥ 140, R1. These 4,784 interactions are defined as high-confidence interacting pairs (HCIPs), with overall LM% achieving 89.3%, 1.74 times higher than the rest of the dataset. Additionally, we considered the 5,334 interactions (80% > LM ≥ 70%) in groups of Z<8, 140 > WD ≥ 35, R1, or R2, as medium-confidence interacting pairs (MCIPs). Interactions in subsets with LM% below 70% were considered low-confidence interactions. The HCIPs and MCIPs containing 10,118 interactions account for 1.53% of all observed interactions, which is particularly stringent compared to previous reports using the AP-MS pipeline^46,47,182^.

#### Hierarchical clustering analysis

Hierarchical clustering on the set of HCIPs and MCIPs that were not flagged for potential cross-contamination was performed using Cluster 3.0 (https://www.encodeproject.org/software/cluster/). Clustering was performed on both bait and prey proteins with the average linkage clustering method, using centered correlation as the similarity metric. We then visualized the clustered data as a heatmap using the TreeView application (https://jtreeview.sourceforge.net/).

#### Performance comparison of WD-scoring with SAINT scoring on our dataset

In addition to WD-scores used in our study, another widely used statistical method for evaluating the probability of protein-protein interactions from the AP-MS experiments is the <u>S</u>ignificance <u>A</u>nalysis of <u>IN</u>Teractome SAINT scoring^166,183^. To assess the performance of WD-scoring on our data comparatively, we further analyzed the spectral counts of the whole dataset obtained from Proteome Discoverer and Scaffold using SAINT scoring. We plotted the number of interactions derived from two scoring algorithms in a series of score cutoffs against LM% (Figure S1H). We observed that, for the set of interactions with two replicates, WD-scoring generally achieved higher LM% for a similar number of interactions compared to SAINT scoring. WD-scoring also achieved a higher range of LM%, reaching ∼95% LM at a cutoff of WD > 1,000, while SAINT scoring only reached ∼79% at the most stringent possible cutoff of SAINT score > 0.99. For the set of interactions with only one replicate, SAINT scores were exclusively below 0.5 and could only reach a maximum LM% of 61%, indicating that SAINT scoring heavily weights the number of replicates and thus is not useful for thresholding the one-replicate set. In contrast, WD-score thresholding on the one-replicate set was able to achieve much higher LM%, such as an 84% LM for WD > 140. These results demonstrated that WD-scoring outperformed SAINT scoring in terms of the LM% metric and the capacity to analyze the AP-MS data in this study.

#### Performance comparison of our peptide and protein quantification pipeline with MaxQuant

The Proteome Discoverer-based approaches^184^ and MaxQuant^165,185^ are two of the most widely used tools for peptide and protein quantification in MS-based proteomics. It has been revealed that Proteome Discoverer generally outperforms MaxQuant in several aspects, including quantification yield, reproducibility, and accuracy in estimating the abundance difference between groups, albeit MaxQuant displayed slightly higher specificity^186^. In this study, we used the Proteome Discoverer 2.5.0 in combination with Scaffold 5.1.0 peptide identification and quantification.

To evaluate whether our analysis pipeline provides advantages over MaxQuant for our dataset, we conducted a comparative analysis using a subset of samples from our previous study analyzed in Proteome Discoverer 2.5.0 and Scaffold 5.1.0 with the Chlamydomonas Proteome from UniProt^17^. We re-analyzed the raw MS data of 67 baits with two samples per bait using MaxQuant v2.5.2.0 with the *Chlamydomonas reinhardtii* V6.1 proteome, supplemented with “common contaminants” provided by MaxQuant. Trypsin digestion was selected with a maximum of 2 missed cleavages allowed. Carbamidomethylation of cysteine was specified as a fixed modification. Oxidation of methionine was specified as dynamic modification. Acetylation was specified as a dynamic modification at the protein N-terminus. Peptide spectrum match (PSM) FDR was tested at 1% and 5%, and protein FDR was set to 1%. For each bait, replicates were paired into protein groups for Label-Free Quantification (LFQ). Unless otherwise specified, the default parameters were used. MaxQuant LFQ intensities for each replicate were then analyzed using the intensity-based SAINT scoring application SAINTexpress v3.6.1 intensity mode. In parallel, we analyzed the same dataset using our Proteome Discoverer + Scaffold pipeline with SAINT scoring using the SAINTexpress v3.6.1 spectral counts mode.

To compare performance, we plotted the number of interactions identified in each approach at various SAINT score thresholds against LM% (Figure S1I). Our pipeline identified 8,168 interactions, ∼13 times more than the 631 identified by MaxQuant. Furthermore, the LM% of all identified interactions in MaxQuant is 63%, compared to 86% in a comparable number of reliable interactions in our pipeline. Given that the localization match percentage is an indicator of the likelihood of true protein-protein interactions^46^, these results suggest that our pipeline outperforms MaxQuant in both quantification yield and interaction accuracy in analyzing our dataset, in line with prior findings^186^.

#### Transmembrane prediction

Protein transmembrane domains were predicted using TMHMM2.0 (https://services.healthtech.dtu.dk/service.php?TMHMM-2.0).

#### Data visualization

The protein-protein interaction networks displayed in this study were visualized and analyzed using an open-source software Cytoscape^187^, with the layout of yFiles Organic Edge Router. The AlphaFold 3 predicted protein structures were visualized and analyzed using ChimeraX 1.9 (https://www.cgl.ucsf.edu/chimerax/). The alignment of the amino acid sequence was conducted using Clustal Omega with default settings (https://www.ebi.ac.uk/Tools/msa/clustalo/).

## ADDITIONAL RESOURCES

Protein-protein interactions are available at https://www.chlamylibrary.org/allTaggedStrains.

The code and files for data analysis are available on GitHub (https://github.com/sophie-skanchy-1/Chlamy_AP-MS_2026) and archived on Zenodo (DOI: 10.5281/zenodo.23603751).

The affinity purification-mass spectrometry proteomics raw data have been deposited to the ProteomeXchange Consortium via the PRIDE^178^ partner repository with the dataset identifier PXD068419 and project DOI 10.6019/PXD068419.

The whole-cell proteomics mass spectrometry raw data have been deposited to the ProteomeXchange Consortium via the PRIDE^178^ partner repository with the dataset identifier PXD086945 and project DOI 10.6019/PXD086945.

The Native-PAGE band mass spectrometry raw data have been deposited to the ProteomeXchange Consortium via the MassIVE partner repository with the dataset identifier MSV000103758

## Supplemental information

**Figure S1.**
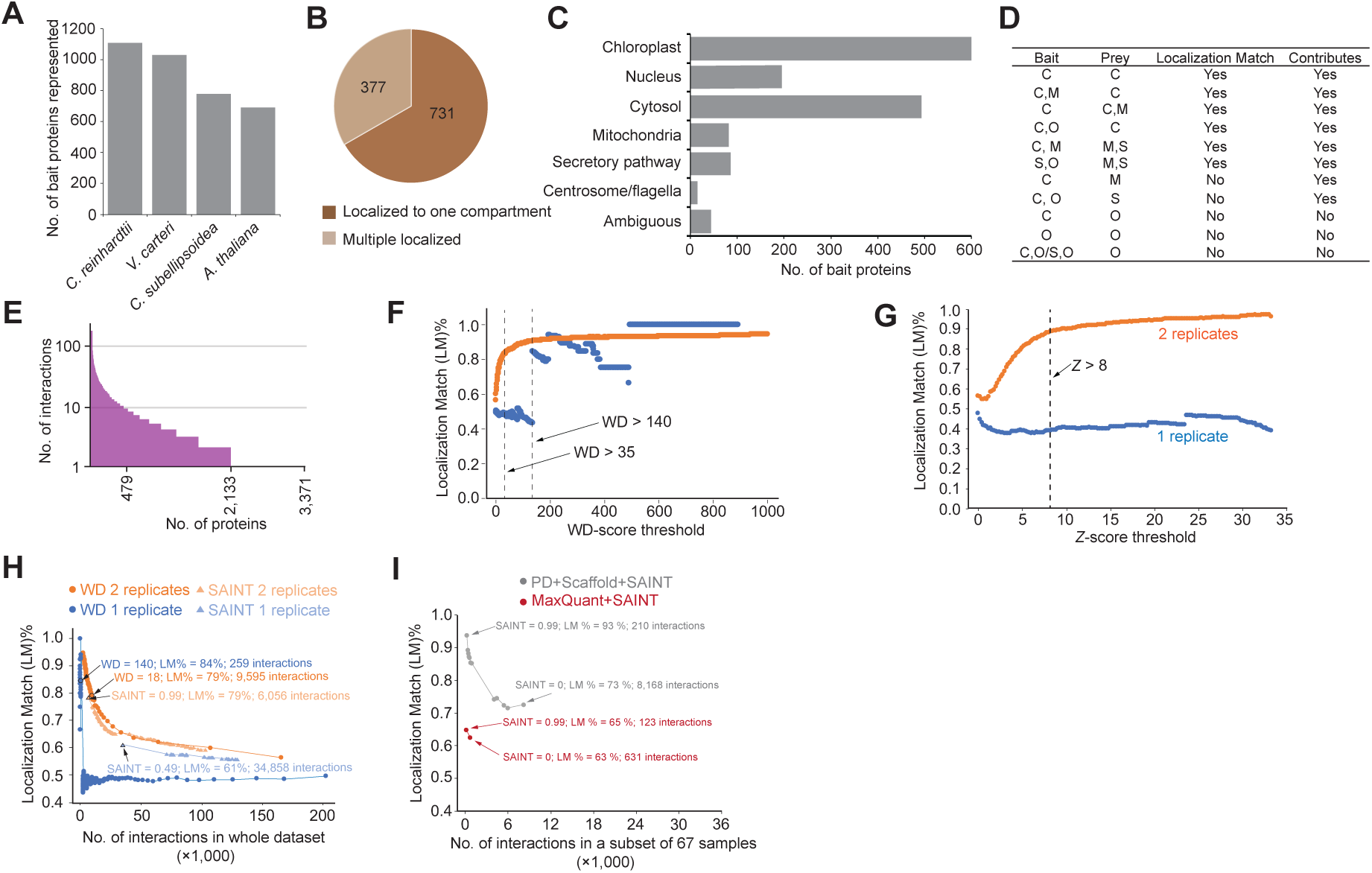
Characteristics, quality, and choice of metrics for the dataset. Related to Figure 1. (A) The number of bait proteins conserved in *Volvox carteri*, *Coccomyxa subellipsoidea*, or *Arabidopsis thaliana*. (B) The number of bait proteins localized in one compartment (dark brown) versus in multiple compartments (light brown). (C) The number of bait proteins per subcellular location. (D) Contributions of all possible localization relationships between bait and prey to the calculation of Localization Match % (LM%). C, chloroplast; M, mitochondria; S, secretory pathway; O, others. (E) All proteins covered in our interaction network (non-self HCIPs and MCIPs) were sorted in decreasing order of the number of interactions. The magenta color indicates proteins with more than one interaction. (F) Localization Match % (LM%) of interactions with WD-scores above designated thresholds. Interactions are categorized into two groups: those found in only one biological replicate (blue) and those detected in both replicates (orange). Dashed lines indicate the WD-score cut-offs at 35 and 140 used to designate confidence levels (Figure 1E). (G) Localization Match % (LM%) of interactions with *Z*-scores above designated thresholds. Interactions are categorized into two groups: those found in only one biological replicate (blue) and those detected in both replicates (orange). (H) Comparison of the Localization Match % (LM%) and the number of interactions between WD-scoring and SAINT scoring of the whole dataset at defined thresholds. PD, Proteome Discoverer 2.5. (I) Comparison of Localization Match % (LM%) and the number of interactions in a subset of 67 bait proteins, two replicates for each, between our peptide quantification pipeline and MaxQuant analysis at defined SAINT scoring thresholds. PD, Proteome Discoverer 2.5.

**Figure S2.**
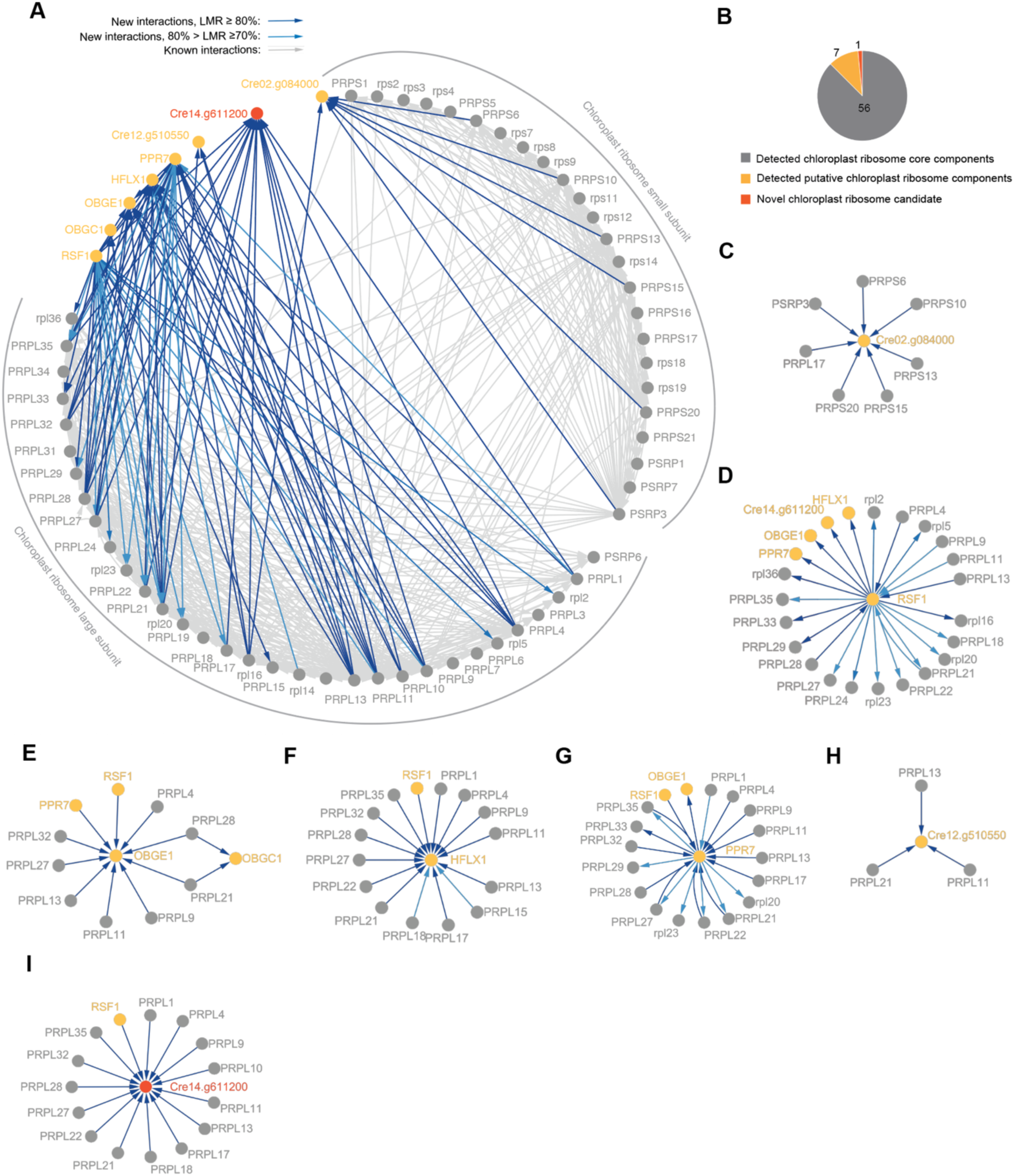
Recovery of known chloroplast ribosome components. Related to Figure 1. (A) Interaction network of the chloroplast ribosome components detected in this study. Throughout the figures, arrows depicting detected previously known interactions are colored in light grey; arrows depicting novel interactions are colored in shades of blue according to their binned localization match (LM) % as shown in Figure 1E. Known components are shown in grey, and components of special interest are shown in color or black. The color-coding profile of the components is consistently applied in Figure S2. (B) The number of known Chlamydomonas chloroplast ribosome components (dark grey), putative chloroplast ribosome components (yellow), and a novel chloroplast ribosome candidate (orange) detected in our study. (C) Interaction map of Cre02.g084000. (D) Interaction map of RSF1 (Cre03.g205600). (E) Interaction map of OBGE1 (Cre10.g433100) and OBGC1 (Cre09.g395600). (F) Interaction map of HFLX1 (Cre16.g665650). (G) Interaction map of PPR7 (Cre01.g048750). (H) Interaction map of Cre12.g510550. (I) Interaction map of Cre14.g611200.

**Figure S3.**
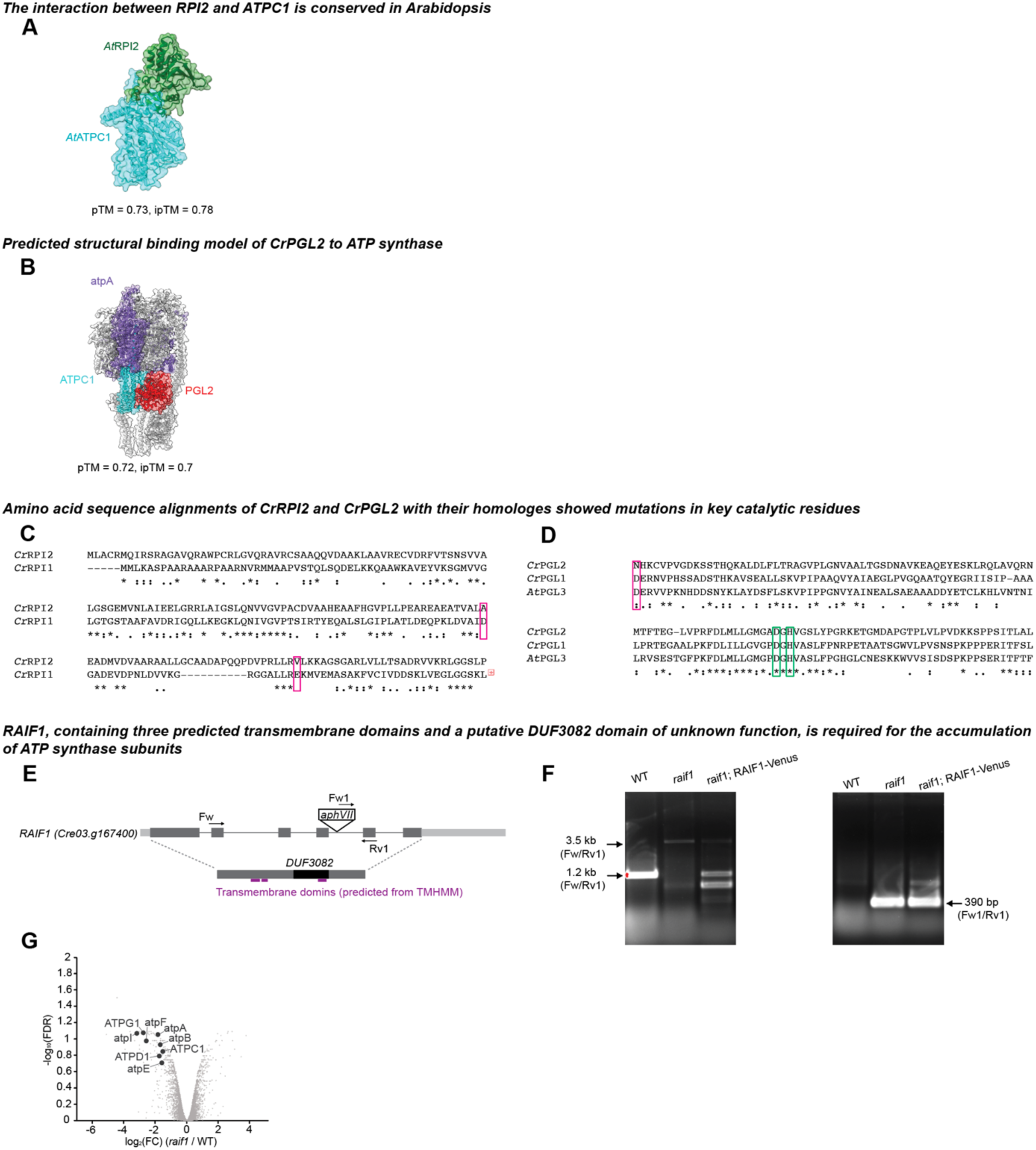
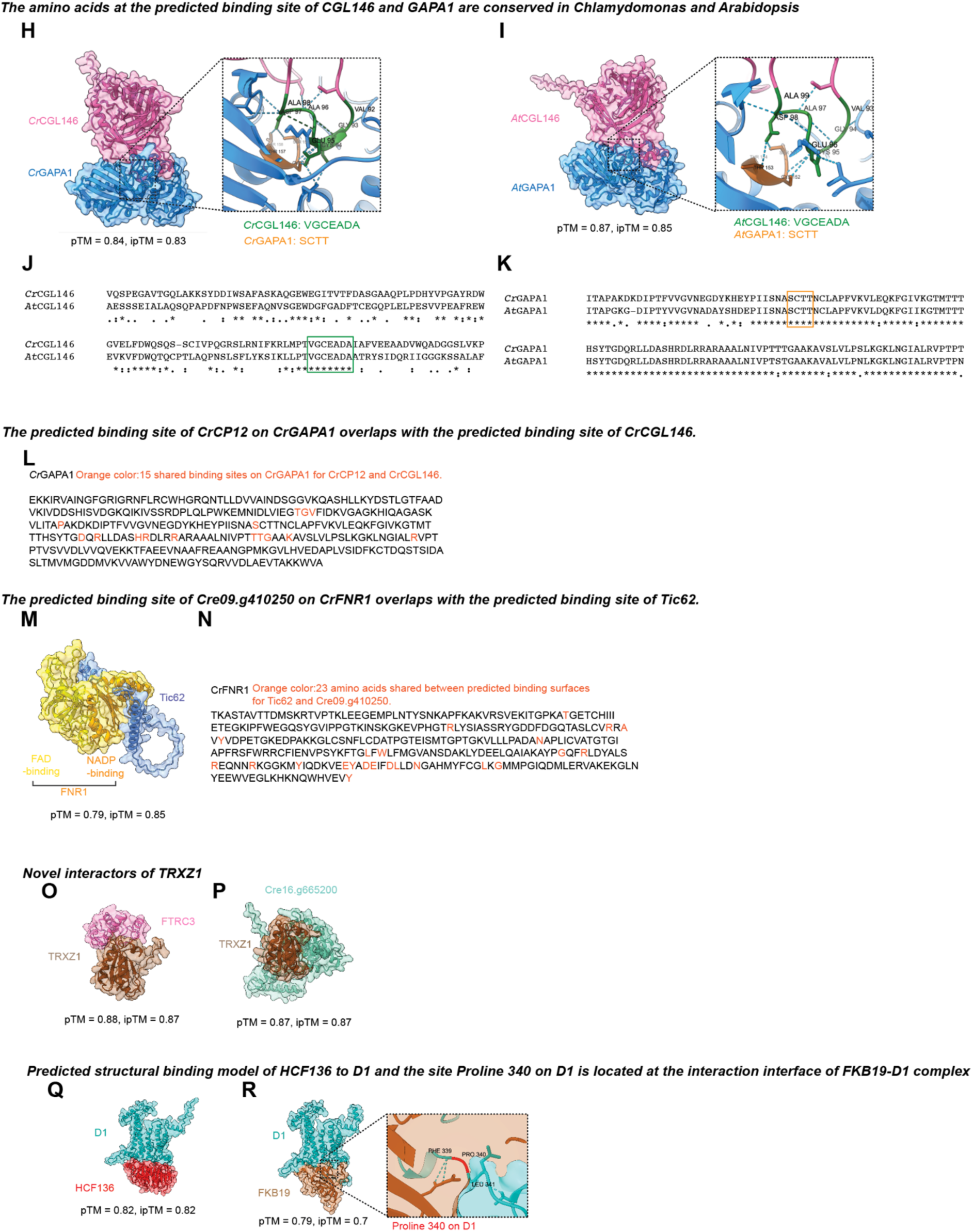
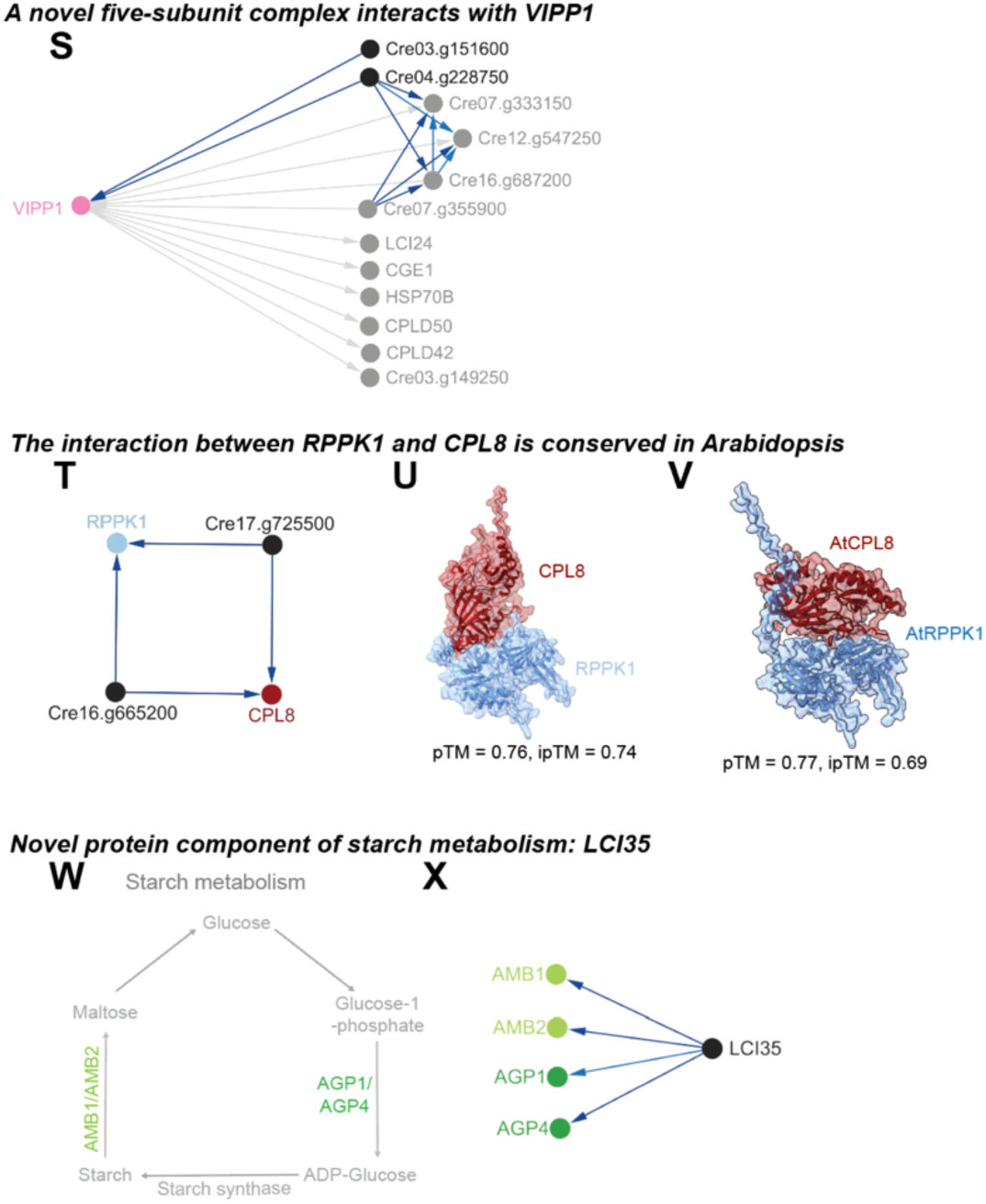
Novel interactors for proteins in ATP synthesis, Calvin-Benson cycle, photosynthesis, thylakoid membrane biogenesis, and chloroplast metabolism. Related to Figures 2, 3, 4, 5, and 6. (A) Predicted structure and binding model of Arabidopsis homologous proteins AtRPI2 (At5G44520) and AtATPC1 (At4G04640). (B) Predicted structure and binding model of ATP synthase and CrPGL2 (Cre08.g370650). (C) Amino acid sequence alignment of CrRPI2 (Cre07.g314600) and CrRPI1 (Cre03.g187450). The two key catalytic residues in CrRPI1, mutated (D115A and E137V) in CrRPI2, are labeled in magenta. (D) Amino acid sequence alignment of CrPGL2 (Cre08.g370650), CrPGL1 (Cre01.g034400), and AtPGL3 (AT5G24400). The one key catalytic residue in both CrPGL1 and AtPGL3, mutated (D150N) in CrPGL2, is labeled in magenta, while the two conserved key catalytic residues are labeled in green. (E) Schematic representation of the *aphVII* cassette insertion in the *raif1* mutant genome and the predicted unknown domain DUF3082 and transmembrane domains of RAIF1. The dark grey rectangles indicate the exons of the *RAIF1* gene. The triangle indicates the insertion of the *aphVII* cassette. Fw/Rv1 and Fw1/Rv1 are primer pairs for PCR verification of the insertion in Figure S3F. (F) PCR verification of the insertion in wild-type (WT), the *raif1* mutant, and its complemented strain (*raif1*; RAIF-Venus) using primer pairs Fw/Rv1 and Fw1/Rv1. (G) Volcano plot of whole-cell proteomics for *raif1* compared to wild-type strain CC-5415 (Table S7). ATP synthase subunits detected in the proteomics are shown in large points and labeled. FDR represents the BH-adjusted p-values, calculated as described in the STAR Methods. FC is the fold-change in abundance in raif1 compared to the abundance in WT. Of the ATP synthase subunits, atpI, ATPG1, and atpF had the largest reductions in raif1: atpI had a ∼9-fold reduction, ATPG1 had a >6-fold reduction, and atpF had a ∼6-fold lower abundance. All ATP synthase subunits except atpH were detected and had statistically significant reductions in abundance compared to WT (t-test p < 0.004). (H) Predicted structure and binding model of Chlamydomonas proteins CrCGL146 (Cre12.g554600) and CrGAPA1 (Cre01.g010900) generated using AlphaFold 3. The zoomed-in image showed the amino acids at the contact interface of CrCGL146 (green) and CrGAPA1 (orange). (I) Predicted structure and binding model of Arabidopsis homologous proteins AtCGL146 (At4G38225) and AtGAPA1 (AT3G26650) generated using AlphaFold 3. The zoomed-in image showed the amino acids at the contact interface of AtCGL146 (green) and AtGAPA1 (orange). (J) Sequence alignment of CrCGL146 and AtCGL146 indicates that the amino acids at the contact interface are conserved. (K) Sequence alignment of CrGAPA1 and AtGAPA1 indicates that the amino acids at the contact interface are conserved. (L) Shared binding sites on CrGAPA1 for CrCP12 (Cre08.g380250) and CrCGL146. (M) Predicted structure and binding model of FNR1 (Cre11.g476750) and Tic62 (Cre06.g269050). (N) Shared binding sites on FNR1 for Tic62 and Cre09.g410250. (O) Predicted structural binding model of FTRC3 (Cre03.g193950) to TRXZ1 (Cre02.g142800). (P) Predicted structural binding model of Cre16.g665200 to TRXZ1. (Q) Predicted structural binding model of D1 (CreCp.g802321) to HCF136 (Cre06.g273700). (R) Predicted structure and binding model of FKB19 (Cre12.g534700) and D1 (CreCp.g802321) showed that Proline 340 of D1 is in the vicinity of the contact sites. (S) The interaction network of VIPP1 reveals two novel interactors, Cre03.g151600 and Cre04.g228750. Interestingly, we observed interactions among five unknown proteins, Cre04.g228750, Cre07.g333150, Cre12.g547250, Cre16.g687200, and Cre07.g355900, suggesting that these proteins may form a multi-subunit complex with VIPP1. Given that Cre04.g228750, Cre16.g687200, and Cre07.g355900 displayed similar sub-chloroplast localization patterns inside the chloroplast, and Cre16.g687200 and Cre07.g355900 are predicted to be transmembrane proteins; these results suggest that this multi-subunit complex is likely located on the thylakoid membrane to assist VIPP1’s function. (T) Interaction network for RPPK1 (Cre08.g378850): Cre17.g725500, Cre16.g665200, and CPL8 (Cre12.g520200). RPPK1 was pulled down by two unknown proteins, Cre16.g665200 and Cre17.g725500. The other shared interactor for these two proteins is a conserved predicted pyridoxamine 5’-phosphate oxidase-like protein, CPL8. Despite the fact that we have not directly tested the interaction between RPPK1 and CPL8 using AP-MS due to the lack of tagged strains, these results suggest that RPPK1 may form a multi-subunit complex with Cre16.g665200, Cre17.g725500, and CPL8 in PRPP biosynthesis. Given that the pyridoxamine 5’ phosphate oxidase is a crucial enzyme in the biosynthesis of vitamin B6, our observation of this multi-subunit complex suggests a potential crosstalk mechanism between PRPP and vitamin B6 biosynthesis. (U) Predicted structural binding model of CPL8 to RPPK1. (V) Predicted structure and binding model of Arabidopsis homologous proteins AtCPL8 (At3G21140) and AtRPPK1 (At2G44530). (W) An overview of starch metabolism. Known enzymes in starch metabolism are indicated in color. The color-coding profile of these enzymes is consistently shown in Figure S3X. The initial step of starch biosynthesis is the production of ADP-glucose from glucose-1-phosphate by ADP-glucose pyrophosphorylase (AGP). Conversely, chloroplast starch breaks down into glucose by a series of enzymes, including beta-amylase (AMB). (X) The interaction network of LCI35 (Cre03.g191300) reveals novel interactions with AMB1 (Cre06.g307150), AMB2 (Cre06.g270350), AGP1 (Cre13.g567950), and AGP4 (Cre03.g188250), enzymes involved in starch metabolism. Given that LCI35 is localized throughout the chloroplast and depleted from the pyrenoid, LCI35 may serve as a regulator for both biosynthesis and degradation of stromal starch. All protein structures and binding models are generated using AlphaFold 3. The pTM represents the predicted template modeling score, while the ipTM indicates the accuracy of the predicted interface in a protein-protein complex.

**Figure S4.**
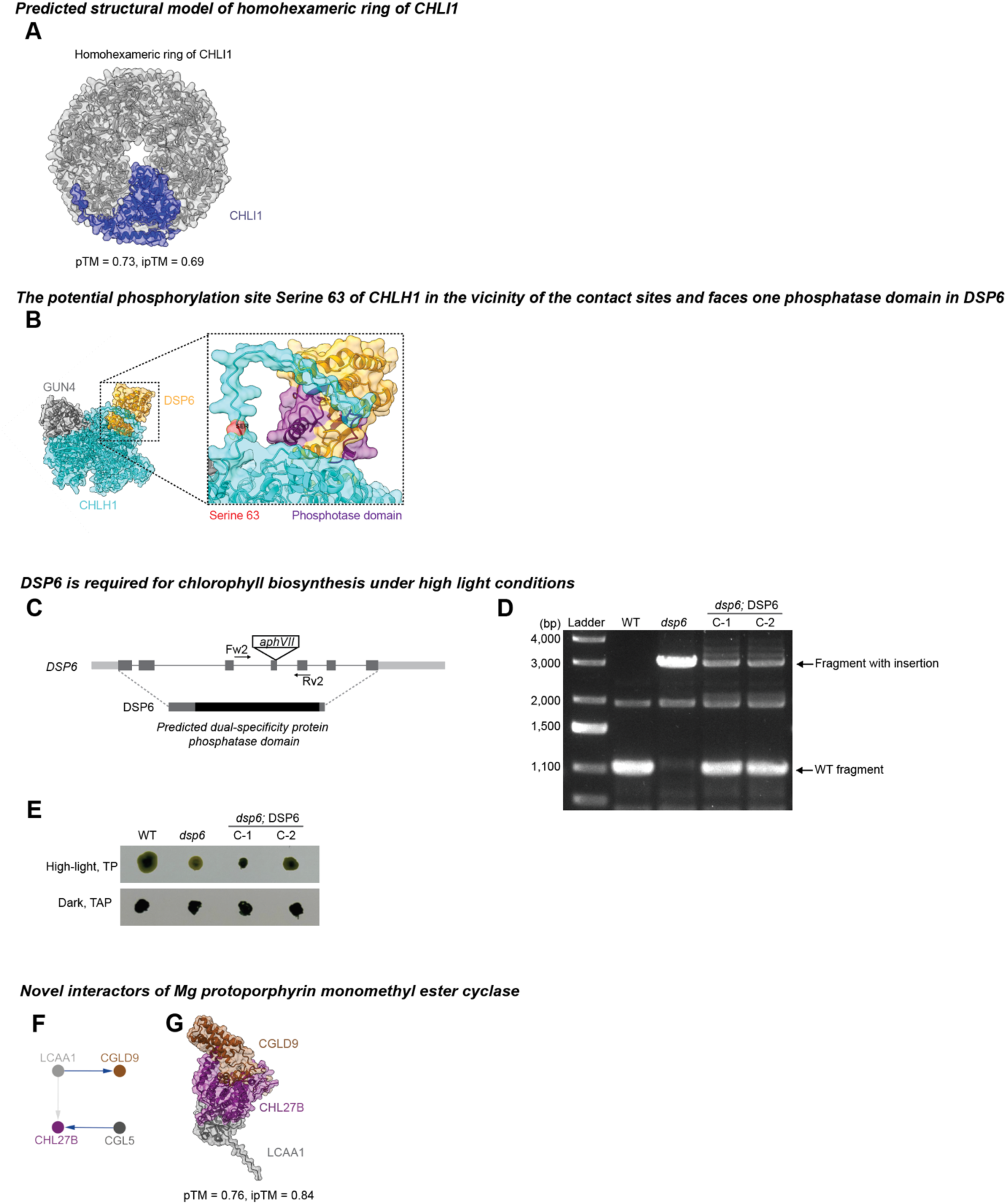
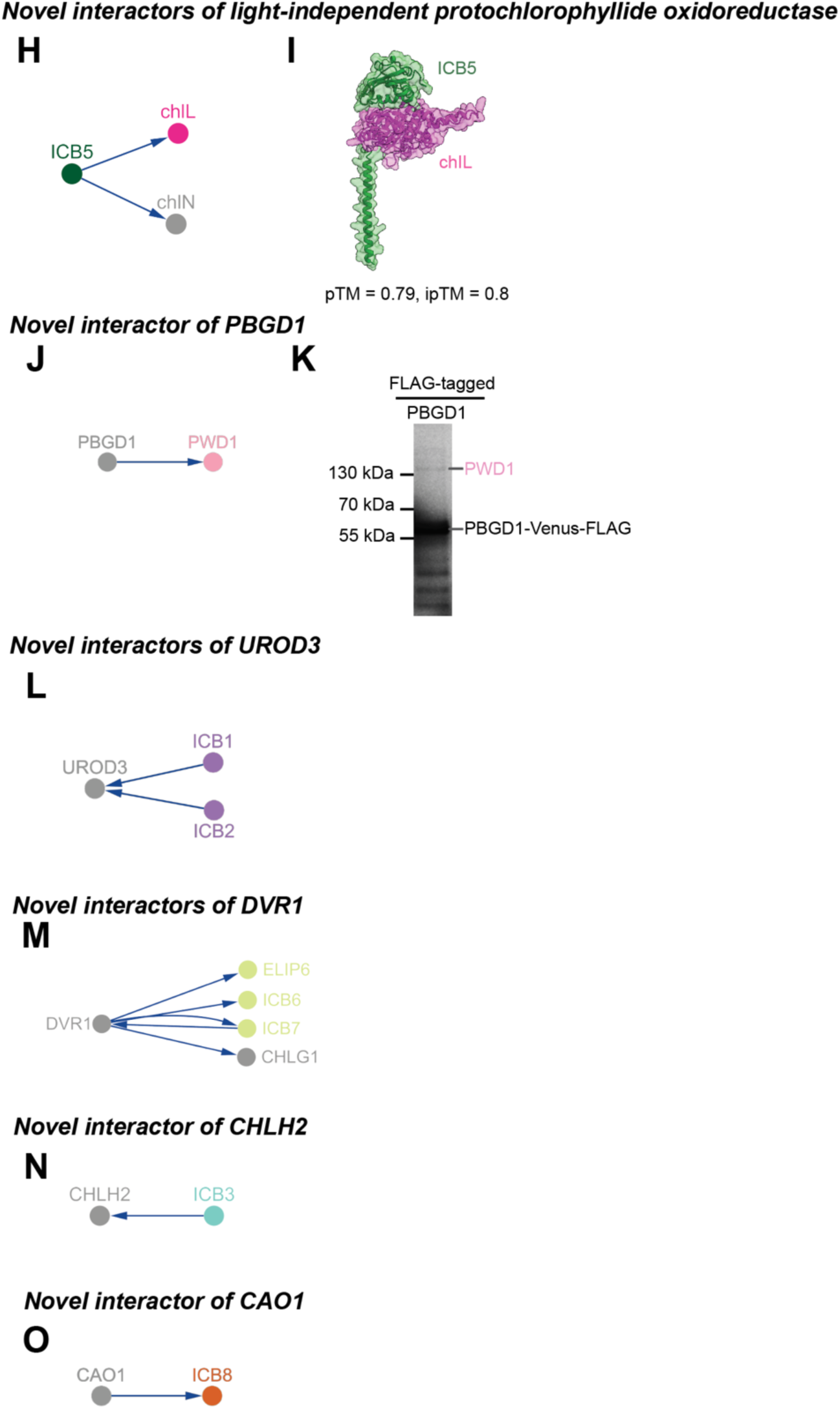
Novel interactions for enzymes in chlorophyll biosynthesis. Related to Figure 7. (A) Predicted structure and binding model of the homohexameric ring of CHLI1 (Cre06.g306300). (B) Predicted structure and binding model of CrCHLH1 (Cre07.g325500) and CrDSP6 (Cre06.g284650) showed that Serine 63 of CHLH1 is in the vicinity of the contact sites and faces one phosphatase domain in DSP6. (C) Schematic representation of the *aphVII* cassette insertion in the *dsp6* mutant genome and the predicted dual-specificity protein phosphatase domain in DSP6. The dark grey rectangles indicate the exons of the *DSP6* gene. The triangle indicates the insertion of the *aphVII* cassette. Fw2/Rv2 is the primer pair for PCR verification of the insertion in Figure S4D. (D) PCR verification of the insertion in wild-type (WT), the *dsp6* mutant, and its complemented strains (C-1 and C-2) using primer pair Fw2/Rv2. (E) Spot growth assays of wild-type (WT), *dsp6* mutant, and its complemented strains under high light (600 μmol photons m^−2^ s^−1^) or dark conditions. Under high-light stress, the *dsp6* mutant becomes yellow, whereas WT and complemented strains remain green. (F) Interaction network for CHL27B (Cre12.g510050) and LCAA1 (Cre12.g490500). We observed that the Mg protoporphyrin monomethyl ester cyclase subunit, CHL27B, interacts with novel interactor CGL5 (Cre16.g661150), in addition to recovering the conserved interaction between CHL27B and LCAA1. We also observed that LCAA1 interacts with novel interactor CGLD9 (Cre13.g569250). (G) Predicted structural binding model of CGLD9, LCAA1, and CHL27B. AlphaFold 3 produced a high-confidence structural interaction model which predicts a binding interface between CGLD9 and CHL27B, suggesting that CGLD9 may interact with CHL27B directly. In contrast, AlphaFold 3 did not produce a confident structural interaction model between CGL5 and CHL27B, suggesting they may interact indirectly. CGLD9 and LCAA1 bind to different domains of CHL27B, raising the possibility that CGLD9, CHL27B, and LCAA1 form a multi-subunit complex in catalyzing the production of divinyl-protochlorophyllide. (H) Interaction network for chlL (CreCp.g802271), chlN (CreCp.g802320), and ICB5. We observed that an underexplored chloroplast-localized protein, ICB5 (Cre01.g013350), pulled down both chlL and chlN, components of light-independent protochlorophyllide oxidoreductase (POR). (I) Predicted structural binding model of ICB5 and chlL. AlphaFold 3 produced a high-confidence structural interaction model between ICB5 and chlL, suggesting that ICB5 interacts with the chlL-chlN complex through direct binding to chlL. These findings suggest that ICB5 could regulate chlorophyll biosynthesis by interacting with light-independent POR. (J) Novel interactor of PBGD1 (Cre16.g663900): PWD1 (Cre17.g719900). We observed that a putative phosphoglucan water dikinase, PWD1, in starch metabolism was pulled down by the porphobilinogen deaminase, PBGD1, which catalyzes the porphobilinogen to hydroxymethylbilane before the branching point in chlorophyll biosynthesis, suggesting a new mechanism underlying the crosstalk between starch metabolism and tetrapyrrole biosynthesis. (K) Coomassie blue-stained SDS-PAGE of the affinity-purified protein complexes of PBGD1 verifies the interaction between PBGD1 and PWD1. Each band with the corresponding size was excised and analyzed by mass spectrometry to identify the associated proteins. (L) Novel interactors of UROD3 (Cre02.g073700): ICB1 (Cre03.g189500) and ICB2 (Cre06.g272200). The uroporphyrinogen decarboxylase UROD3 was pulled down by a putative pyrophosphatase ICB1 and a Sel1-like protein ICB2 separately. Considering that both ICB1 and ICB2 were localized at the chloroplast envelope, this suggests that the UROD3-mediated conversion of uroporphyrinogen III to coproporphyrinogen III takes place close to the chloroplast envelope. (M) Novel interactors of DVR1 (Cre01.g042800): ELIP6 (Cre13.g576760), ICB6 (Cre02.g095077), ICB7 (Cre01.g054500), and CHLG1 (Cre06.g294750). The 3,8-divinyl protochlorophyllide a 8-vinyl reductase DVR1 bidirectionally interacts with a predicted NADP transhydrogenase ICB7, potentially catalyzing the interconversion between NADH and NADPH. Given that DVR1 uses NADPH as a reductant, ICB7 could be the protein providing NADPH to power DVR1. Additionally, we observed that DVR1 pulled down CHLG1, the enzyme catalyzing a reaction right after DVR1. Considering that CHLP1 bidirectionally interacts with DVR1, our observations suggest that DVR1, CHLG1, and CHLP1 may form a complex to facilitate the metabolite channeling in adding a phytol chain to the chlorin ring. (N) Novel interactor of CHLH2 (Cre11.g477625): ICB3 (Cre07.g325755). (O) Novel interactor of CAO1 (Cre01.g043350): ICB8 (Cre17.g731350).

**Table S1. 1,108 tagged proteins used as baits in this study.** Related to Figure 1. Gene names and annotations were retrieved from the Chlamydomonas proteome V6.1 from Phytozome (https://phytozome-next.jgi.doe.gov/info/Creinhardtii_v6_1, genome version 6.1). The number of transmembrane domains was determined using TMHMM (https://services.healthtech.dtu.dk/services/TMHMM-2.0/). Localizations were experimentally determined in our previous studies^17,46^.

**Table S2. Whole list of protein-protein interactions identified in this study.** Related to Figure 1. Interactions flagged for possible cross-contamination as described in the STAR Methods are denoted with a negative sign on the WD-score and % Localization Match metrics. “p (Number of Replicates)” indicates the number of replicates in which the interaction occurred. Gene names, annotations (“Info”), and Arabidopsis conservation were retrieved from the Chlamydomonas proteome V6.1 from Phytozome, with new gene names introduced in this study added to Tables S1, S2, and S4-8 when relevant. Experimental localizations were observed in our previous studies^17,46^. Predicted localizations were obtained from PB-Chlamy^17^ and PredAlgo^16^. GreenCut IDs were obtained from Karpowicz *et al.*, 2011^188^.

**Table S3. Predicted localizations of Chlamydomonas proteins (genome V6.1) by PB-Chlamy.** Related to Figure 1. Comparison of PB-Chlamy localization predictions for V6.1 and V5.6 of the Chlamydomonas genome.

**Table S4. List of high- and medium-confidence protein-protein interactions identified in this study.** Related to Figure 1. Interactions with LM% ≥ 70% (including interactions flagged for possible cross-contamination). All information provided is from the same sources as described for Table S2.

**Table S5. Peptide sequences of Coomassie blue-stained protein bands identified by mass spectrometry analysis.** Related to Figures 2, 4, 6, and 7. Analysis of gel slices was performed as described in the STAR Methods.

**Table S6. Protein sequences for structural interaction modeling using AlphaFold 3.** Related to Figures 2, 3, 4, 5, 6, and 7. TargetP predicted chloroplast transit peptides are labeled in red and were removed from the sequences when running AlphaFold 3 predictions.

**Table S7. Whole-cell proteomics analysis of the *raif1* mutant compared to WT and *raif1*; RAIF1-Venus.** Related to Figure 2. Whole-cell proteomics was performed as described in the STAR Methods.

**Table S8. Protein components of Coomassie blue-stained native complexes identified by mass spectrometry following Native-PAGE separation.** Related to Figures 6 and 7. Native-PAGE and analysis of gel slices were performed as described in the STAR Methods.

## Declaration of generative AI and AI-assisted technologies in the manuscript preparation process

During the preparation of this work, the authors used Claude Fable 5.1 and ChatGPT-5.6 for assistance with phrasing and proofreading for errors. The authors reviewed and edited the output as needed and take full responsibility for the content of the published article.

## Notes

https://www.chlamylibrary.org/

https://github.com/sophie-skanchy-1/Chlamy_AP-MS_2026

### Competing Interest Statement

The authors have declared no competing interest.

